# An Organotypic Human Skin Model for Arbovirus Infection

**DOI:** 10.64898/2026.12.16.774479

**Authors:** Ariel J. Asuzano, Jan Lawrenz, Lia-Raluca Olari, Shreyans Chatterjee, Hanna Reßin, Juliane Nell, Jana Krüger, Thomas F. E. Barth, Jan Münch, Rüdiger Groß

## Abstract

Mosquito-borne infections such as Zika virus (ZIKV) begin in the skin, where deposited virus replicates locally before disseminating. This spatially and temporally confined window is arguably the decisive step of infection, but is hard to access experimentally. Animal models are physiologically divergent, human skin explants are variable and scarce, and two-dimensional cultures lack tissue architecture and any route for intradermal delivery. Here, an organotypic full-thickness human skin equivalent at the air–liquid interface (ALI-Skin) is established from primary fibroblasts and keratinocytes on a chitosan-stabilized collagen scaffold, to model arbovirus infection at the “site of bite”. Mature ALI-Skins support productive ZIKV replication after intradermal microinjection mimicking a bite, with titers rising several orders of magnitude within five days. Infection-associated transcriptional changes are dominated by interferon-stimulated genes, with type I interferon signaling most strongly enriched and dermal matrix transcripts depleted; ALI-Skins accordingly release cytokines in an infection-dependent manner. As proof of concept for in-tissue antiviral testing, co-injected NITD008, an adenosine analog polymerase inhibitor, suppresses replication by 2.67 log₁₀ (∼470-fold) and dampens this cytokine response. The model provides a reproducible, animal-free human system for dissecting the earliest events of arbovirus transmission and for evaluating locally delivered antivirals and, potentially, antibody- or vaccine-mediated protection.

## Introduction

Mosquito-borne viruses, especially of the Flavivirus and Alphavirus families, present a large and constantly expanding burden on human health. Dengue virus (DENV) alone accounts for an estimated hundreds of millions of infections annually [1,2], while Zika virus (ZIKV) re-emerged in 2015 to cause an epidemic in South America associated with congenital malformation and Guillain-Barré syndrome [3,4], and chikungunya virus (CHIKV) continues to cause explosive outbreaks with long-lasting joint pain [5]. The geographic range of the principal vectors, *Aedes aegypti* and *Aedes albopictus*, is expanding with rising temperatures and human movement, bringing autochthonous transmission of these viruses into temperate regions including southern Europe [6]. Despite this, the clinical tools to manage these diseases are sparse: no antiviral is licensed for any arbovirus [7] and vaccine coverage is partial, serotype- and serostatus-dependent for DENV, absent for ZIKV, and only recently available for CHIKV [8]. In practice, prevention thus still rests on vector control, repellents, and the avoidance of bites.

Vector-borne infections transmitted by blood-feeding insects begin in the skin. A probing female *Aedes* mosquito lacerates the dermis and deposits saliva, containing anti-hemostatic, vasodilatory and immunomodulatory factors [9,10], while probing for blood vessels. Despite the fact that only nanoliters of saliva are secreted by the mosquito, infected animals may deposit thousands to millions of infectious virus particles [11]. The resulting bite site is characterized by an edema that retains inoculated virus locally, and by a rapid neutrophil influx that coordinates an innate program which, paradoxically, recruits virus-permissive myeloid cells into the lesion, which enhances rather than restricts infection, an effect demonstrated for Semliki Forest and Bunyamwera viruses, where neutrophil depletion or inflammasome blockade abolished bite-mediated enhancement [12]. Virus delivered by needle in the presence of an uninfected bite likewise produces more severe disease than needle inoculation alone [13], and the host response to mosquito-transmitted virus differs from that elicited by needle inoculation [14]. The bite site is therefore not a passive entry wound but an active determinant of whether a systemic infection is established.

The cellular targets for this early amplification are resident skin cells: human dermal fibroblasts, epidermal keratinocytes and immature dendritic cells. They are permissive to ZIKV, with entry mediated by several adhesion and entry factors (DC-SIGN, AXL, Tyro3 and to a lesser degree TIM-1) and a dominant role for the TAM receptor AXL [15]. Infection of skin fibroblasts induces TLR3, RIG-I and MDA5 together with interferon-stimulated genes including OAS2, ISG15 and MX1, and is sensitive to both type I and type II interferon [15]. Comparable permissiveness of keratinocytes has been shown for West Nile and Dengue viruses [16,17]. Langerhans cells and dermal dendritic cells contribute further, though their roles are subject to discussion: in a human skin model, DC-SIGN-expressing dermal dendritic cells were preferentially infected over langerin⁺ Langerhans cells, which were not productively infected yet still transmitted ZIKV efficiently to target cells [18]. The prevailing model is thus one of local replication in the dermis and epidermis, followed by drainage to regional lymph nodes and systemic dissemination. Notably, evidence for direct intra-vascular delivery of virus also exists, primarily for West Nile virus, indicating that a fraction of transmission events may bypass skin amplification entirely [11]. The relative contribution of the cutaneous and the direct-hematogenous route in natural transmission remains unresolved.

Current approaches for studying skin infection by arboviruses rely on murine models, human tissue explants or 2D skin cell cultures; all presenting limitations especially concerning their usability for evaluating antiviral approaches. Murine models, particularly interferon receptor-deficient strains such as A129/AG129 and Ifnar1⁻/⁻, permit robust ZIKV replication and have been indispensable for pathogenesis and antiviral efficacy studies [19]; mosquito-bite delivery has likewise been modeled in mice, although with alphaviruses and orthobunyaviruses rather than ZIKV [12]. They are, however, murine: skin architecture, keratinocyte biology, dendritic cell subsets and interferon competence all differ from human [20], and the very immunodeficiency that permits infection removes the innate responses one typically wants to study. Human skin explants preserve the full architecture and resident immune compartment and have been used to support

ZIKV and Mayaro virus replication [21] and antibody-dependent enhancement of DENV and ZIKV infection [22]. Explants are, however, constrained by donor availability and inter-donor variability, by anatomical site, by very limited viability in culture, absence of proliferation and repair; the strengths and limitations of the explant approach have been reviewed in detail [23]. Two-dimensional monoculture of primary keratinocytes or fibroblasts, finally, is tractable and reproducible but discards stratification, barrier function, dermal–epidermal compartmentalization, and the possibility of intradermal delivery altogether.

Organotypic full-thickness skin equivalents cultured at the air–liquid interface (ALI) occupy the space between these. A fibroblast-populated collagen dermis supports a keratinocyte epidermis which, once raised to the air interface, stratifies and cornifies into a barrier that recapitulates the layered architecture of native epidermis [24,25]. Such reconstructed models are established and, in the case of reconstructed human epidermis, regulatorily validated: they underpin the OECD test guidelines for skin irritation and corrosion (TG 439, TG 431) and are widely used in cosmetics and dermatological safety testing following the European ban on animal testing for cosmetic ingredients [26–28]. Their virological application has been limited and largely confined to viruses for which skin is the major site of infection: organotypic raft cultures are the standard system for human papillomavirus, and reconstructed human epidermis has been applied to herpes simplex virus [29,30].

Here, we present a full-thickness, stratified organotypic human skin model grown at air–liquid interface (ALI-Skin), which contains a fully stratified epidermis and dermis on collagen support, and supports productive infection by ZIKV, used as relevant human-pathogenic model arbovirus.

## Results

### A chitosan-stabilized collagen scaffold supports a stratified full-thickness skin equivalent

Full-thickness ALI-Skins were assembled in 12-well cell-culture inserts as multiple layers of ECM and primary human skin cells. An acellular chitosan–collagen base layer was cast first, followed by a primary dermal fibroblast-populated collagen dermal compartment. After one day of submerged culture, primary human epidermal keratinocytes were added apically. After one more day of culture, the system was raised to the air–liquid interface (Figure 1A). The role of chitosan is to limit the contractile forces exerted by the fibroblasts, which would otherwise shrink the tissue. After airlift, ALI-Skins underwent progressive keratinocyte differentiation. Hematoxylin and eosin staining showed an incompletely stratified epithelium with early differentiation at 6 days post-airlift, a developing cornified layer by 10 days, and a fully established epidermis comprising stratum basale, stratum spinosum, stratum granulosum and stratum corneum from approximately 12 days onward (Figure 1B). ALI-Skins retained this architecture through 22 days post-airlift, the latest timepoint examined (Figure S1). For further experiments, we therefore used the window from 14–21 days post-airlift, as this timeframe represents fully stratified, organotypic human skin.

**Figure 1.**
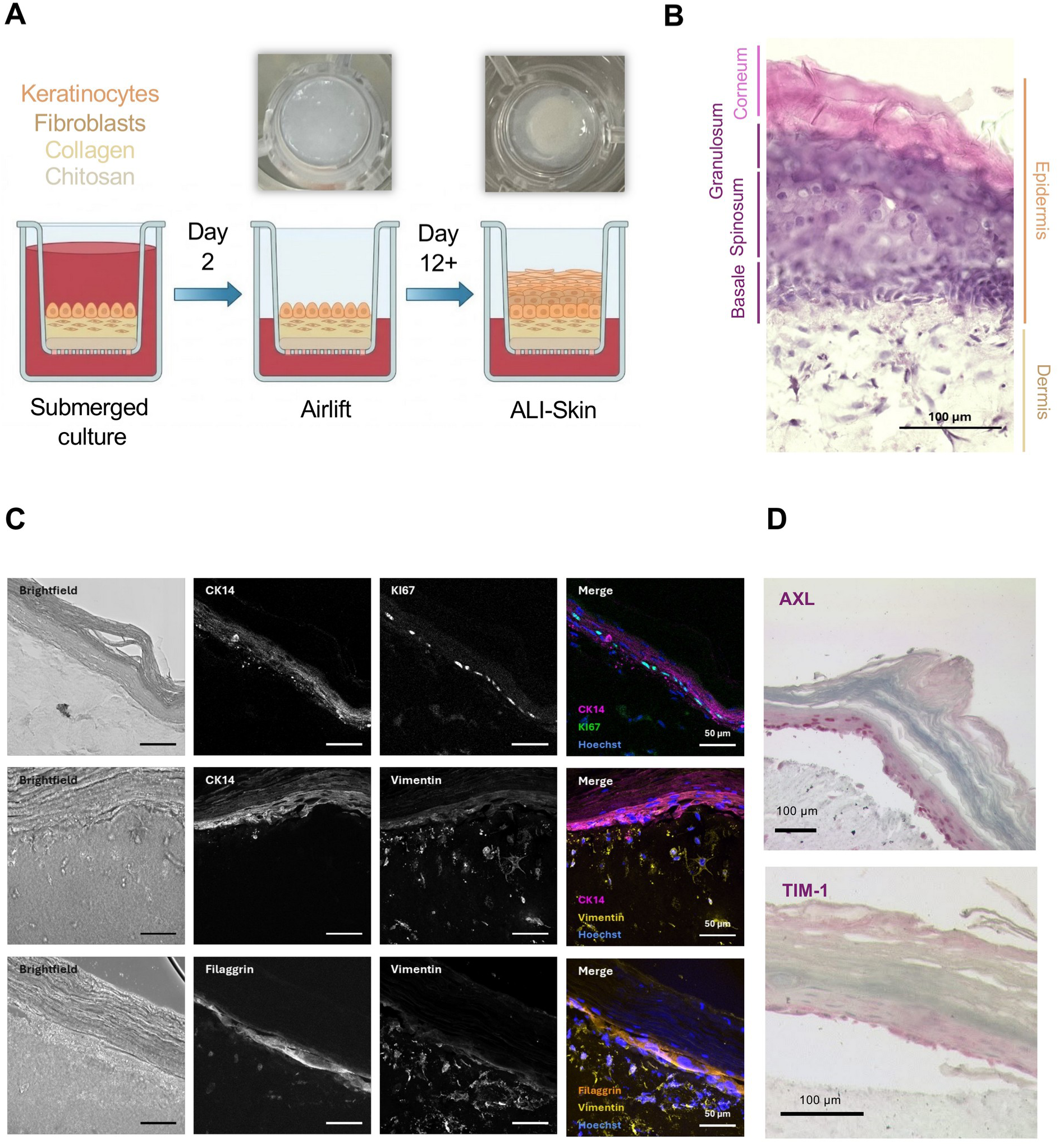
Construction and characterization of a full-thickness human skin equivalent at the air–liquid interface (ALI-Skin). (A) Schematic of ALI-Skin assembly and culture. An acellular chitosan–collagen base layer limits gel contraction; a fibroblast-populated collagen dermal layer is cast above it; keratinocytes are seeded on the dermal surface and the ALI-Skin is raised to the air–liquid interface after 2 days and matured with medium exchange every 2–3 days, with the stratum corneum established by day 12 (Day 12+); macroscopic views at day 2 and day 12+ post-airlift are shown. (B) Hematoxylin and eosin (H&E) staining of a mature ALI-Skin within the experimental window, with stratum basale, spinosum, granulosum and corneum indicated. (C) Immunofluorescence for cytokeratin 14 and Ki67 (20×), cytokeratin 14 (CK14) and vimentin (63×), and filaggrin and vimentin (63×), with brightfield for orientation and the Hoechst nuclear counterstain shown in the merge. (D) Immunohistochemistry for the candidate entry factors AXL and TIM-1 in uninfected ALI-Skins. Scale bars, 100 µm in (B) and (D); 50 µm in (C). Fluorescence microscopy images were acquired using a Leica TCS SP8 confocal microscope.

Cell-type-specific markers confirmed the expected compartmentalization (Figure 1C, D), with cytokeratin 14 (CK14) present in the stratified epidermal compartment (concentrated in the basal and immediately suprabasal layers) and Ki67-positive nuclei confined to the basal layer, consistent with a retained proliferative compartment at the dermal–epidermal boundary and with terminal differentiation of the overlying strata. Vimentin-positive cells with fibroblast morphology were distributed throughout the dermal collagen compartment and were absent from the epidermis. Terminal epidermal differentiation was confirmed by filaggrin, which localized to the stratum granulosum and corneum of mature ALI-Skins, consistent with formation of a competent cornified envelope (Figure 1C). As permissiveness to flaviviruses depends on expression of entry factors, we further examined the ALI-Skin for the phosphatidylserine receptors implicated in ZIKV entry. Immunohistochemistry detected AXL, the dominant TAM-family entry receptor in human skin [15], concentrated in the basal and suprabasal epidermal layers, with weaker and more diffuse TIM-1 staining (Figure 1D). This matches the expression of these proteins on the primary skin cells used to build the ALI-Skin (Figure S2) and their reported distribution in human skin. The resident cells of the ALI-Skin thus express entry factors likely to render them permissive to arbovirus infection.

### Intradermal microinjection of ZIKV establishes productive and reproducible infection

To model virus deposition during mosquito probing, mature ALI-Skins were injected with 1.25 × 10⁴ PFU of ZIKV-FB-GWUH-2016 (a dose set by pilot experiments of virus titrations, Figure S3) using an ultrathin 0.2 mm needle (Figure 2A), injecting a total volume of 25 μl at ca. 0.5–1 mm depth. ALI-Skins were washed from the bottom of the inserts 4 h after injection to remove residual inoculum and transferred to fresh medium; basal medium was then sampled at 0 days post-infection (dpi) and harvested and fully replaced at 2, 5 and 7 dpi. As controls, we applied an identical volume of UV-inactivated virus in the same manner to differentiate replication from inoculum or applied the same volume epidermally to study barrier function of the epidermis.

**Figure 2.**
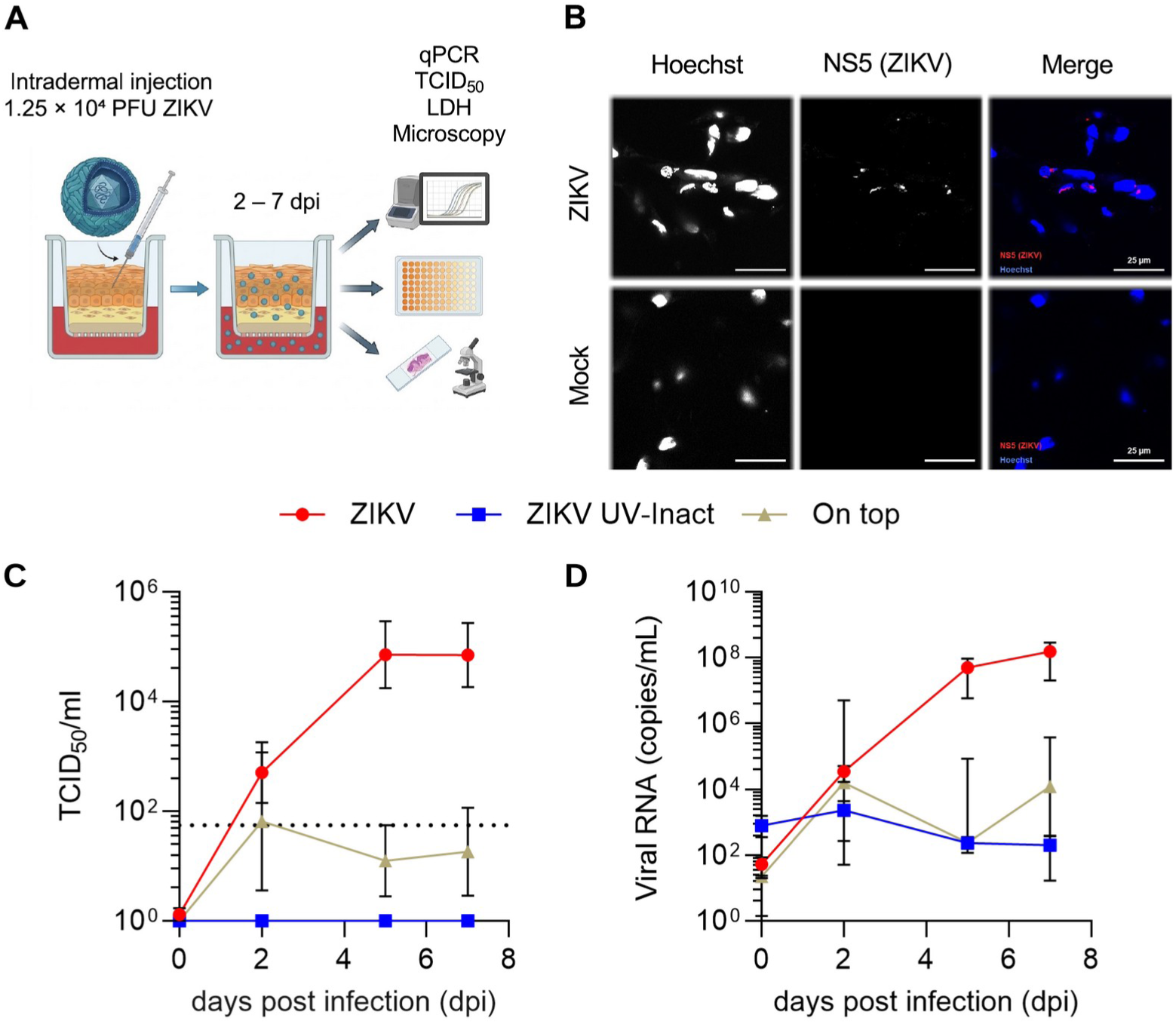
Intradermal microinjection of ZIKV establishes productive and reproducible infection. (A) Schematic of infection: mature ALI-Skins received a single 25 µl injection delivering 1.25 × 10⁴ PFU of ZIKV GWUH via 3–4 insertions, then were incubated and sampled at 0, 2, 5 and 7 dpi, with full harvesting at 7 dpi; the resulting samples were used for staining, TCID_50_ titration and qPCR. (B) Representative immunofluorescence images of ZIKV NS5 (red) and Hoechst nuclear counterstain (blue) in ZIKV-injected and blank ALI-Skins at 7 dpi. Scale bars, 25 µm. (C) Infectious titer (TCID_50_) and (D) viral RNA (qPCR) in basal supernatant over time for injected ZIKV, UV-inactivated ZIKV and virus applied topically to the intact surface. In both panels, n = 3 independent batches; geometric mean and SD; dotted line in (C), limit of detection of the TCID_50_ assay. Samples with no detectable infectious virus or viral RNA are plotted at 1 TCID_50_/mL or 1 copy/mL respectively. Fluorescence microscopy images were acquired using a Leica TCS SP8 confocal microscope.

Infection was initially analyzed by staining sectioned ALI-Skins for ZIKV-NS5, the viral RNA-dependent RNA polymerase, a nonstructural protein that is absent from input virions and accumulates in the nucleus of productively infected cells. Indeed, tissues injected with ZIKV but not medium (mock) showed expression of NS5 within nuclear regions, as confirmed by Hoechst counterstaining (Figure 2B). Its detection therefore marks de novo viral protein synthesis rather than residual inoculum, identifying productively infected cells. Accordingly, infectious viral titer in the basal compartment rose from the limit of detection at 0 dpi to a plateau of ∼10 ^5^ TCID_50_/mL at 5 dpi, which was maintained until the end of the experiment at 7 dpi (Figure 2C). Viral RNA in the same supernatants followed the same trajectory, reaching up to 10^8^ copies/mL (Figure 2D). The same pattern was observed in every infected batch assembled over the course of the study (n = 8 independently assembled batches, each a separate differentiation run from its own cell preparations; Figure S4). UV-inactivated virus, injected at the same dose and handled identically, remained at the limit of detection at every timepoint (Figure 2C, D). Live virus applied topically to the intact ALI-Skin surface at the same dose and volume used for injection (1.25 × 10⁴ PFU in 25 µl), rather than injected, produced titers well below the injected arm in all batches tested. All eight separately differentiated batches of ALI-Skin evaluated in this manuscript supported productive replication with the same kinetics, plateauing by day 5, though absolute 7 dpi titers spanned roughly two log₁₀ (Figure S4). Given that ZIKV displays a notable cytopathic effect, we further assessed whether LDH release, commonly used to assess cell death in complex in vitro models, may be used as an indirect readout of progressing infection. Infected and UV-inactivated ALI-Skins released comparable amounts of LDH at 2 and 5 dpi, whereas at 7 dpi infected ALI-Skins released 1.7-fold more than UV-inactivated ALI-Skins from the same batches (*p < 0.05), indicating that cytotoxicity attributable to replication rather than to injection emerges only late, at the timepoint used for transcriptomic analysis (Figure S7A). Together, these controls indicate that productive infection requires both replication-competent virus and physical breach of the cornified layer. The intact stratum corneum of the mature ALI-Skin is therefore functional as a barrier to ZIKV, and the requirement for injection mirrors the requirement for a proboscis *in vivo*.

### ZIKV infection induces an interferon response and depletes dermal transcripts

To investigate how resident skin cells respond to productive ZIKV infection, total RNA from ALI-Skins was sequenced at 7 dpi and ZIKV-infected ALI-Skins were compared with UV-inactivated controls (n = 3 per arm). Of 16,719 expressed host genes, 108 were differentially expressed at q < 0.05, 71 higher and 37 lower in infected ALI-Skins (Figure 3A). The induced set is dominated by interferon-stimulated genes: ISG15 (log₂ fold change +2.97), RSAD2 (+3.68), MX2 (+2.60), OASL (+2.64), IFIT1 (+2.55), IFI44L (+1.89), MX1 (+1.84), OAS1 (+1.70) and BST2 (+1.68), alongside the interferon-induced chemokines CXCL11 (+1.49) and CXCL10/IP-10 (+1.21), the transcription factors IRF7 (+1.52) and STAT1 (+0.95), and the class I MHC genes HLA-A, HLA-B, HLA-C and HLA-F (+0.83 to +1.14). The cytosolic RNA sensors RIG-I (RIGI, +1.33) and MDA5 (IFIH1, +1.35) were themselves induced. The depleted set is almost entirely dermal: fibrillar collagens and collagen-processing transcripts (COL1A2, COL3A1, COL21A1, PCOLCE), other matrix constituents (VCAN, DPT, LAMA2, LAMA4, SVEP1, ADAMTS1), fibroblast cytoskeletal and contractile transcripts (VIM, ACTA2, TAGLN, MYLK, SYNPO2, NEXN) and fibroblast-secreted factors (CXCL12, A2M, C3, PTX3), each falling by 0.9 to 1.8 log₂ units.

**Figure 3.**
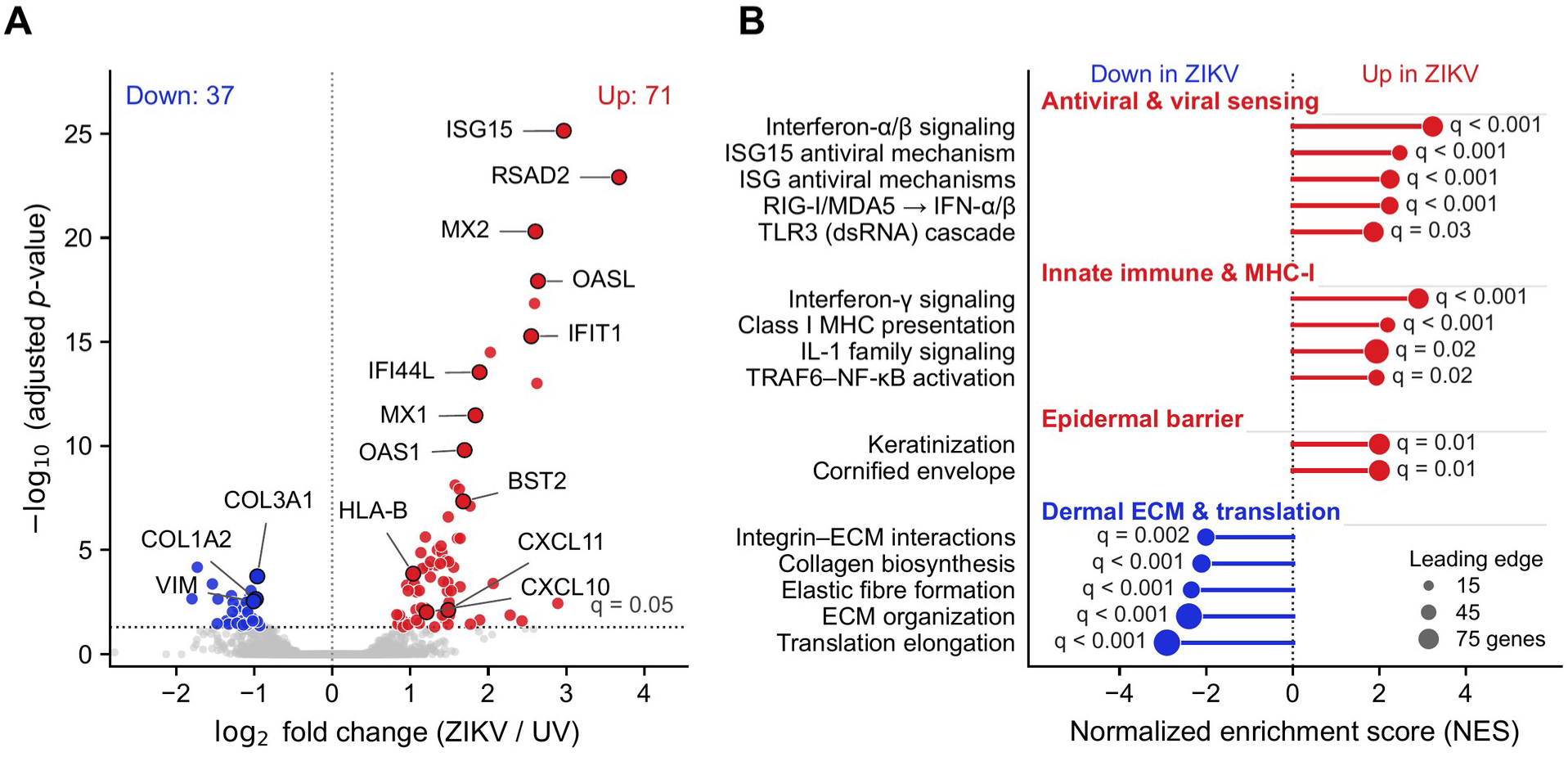
ZIKV infection induces a cell-intrinsic interferon program and depletes dermal transcripts. Total RNA was sequenced from whole ALI-Skins infected with ZIKV or mock-infected with UV-inactivated ZIKV at 7 dpi (n = 3 ALI-Skins per arm). ZIKV genome and ERCC spike-in reads were excluded before host normalization. (A) Volcano plot of 16,719 expressed host genes, ZIKV versus UV-inactivated. Red, significantly higher in ZIKV (71 genes); blue, significantly lower (37 genes); gray, not significant. Horizontal dotted line, Benjamini–Hochberg q = 0.05; vertical dotted line, no change. Selected interferon-stimulated genes, chemokines, class I MHC and dermal transcripts are labeled. (B) Preranked gene set enrichment against Reactome, genes ranked by the DESeq2 Wald statistic. Selected non-redundant pathways reaching FDR q < 0.05 in the primary analysis are shown. Dot position, normalized enrichment score; dot area, number of leading-edge genes; labels, Benjamini–Hochberg FDR from 1,000 permutations. Red, enriched in ZIKV-infected ALI-Skins; blue, depleted. All 118 significant Reactome terms, together with batch-blocked sensitivity results, are given in Supplementary Table 2.

Preranked enrichment against Reactome illustrates this response at a pathway level (Figure 3B). Interferon Alpha/Beta Signaling was the strongest of the 118 terms reaching q < 0.05 (normalized enrichment score +3.23; Supplementary Table 2), followed by Interferon Signaling (+2.97), ISG15 Antiviral Mechanism (+2.47), Antiviral Mechanism by IFN-stimulated Genes (+2.25) and DDX58/IFIH1-mediated Induction of Interferon-Alpha/Beta (+2.24); folding, assembly and peptide loading of class I MHC was also enriched (+2.19). Among the pattern-recognition receptors, RIG-I and MDA5 transcripts were induced and the corresponding Reactome term was among the strongest enrichments, whereas TLR3 itself was unchanged (q = 0.999) and the TLR3 Cascade term, nominally enriched in the primary analysis (q = 0.03), did not survive batch blocking (q = 0.32). In two-dimensional fibroblast culture TLR3, RIG-I and MDA5 transcripts are all induced within 6 h of ZIKV infection and peak at 48 h [15]; a single organotypic sample at 7 dpi therefore reports which sensor transcripts remain elevated a week into infection, not which sensor initiated the response.

Further, two coherent Reactome categories were depleted. The first is protein synthesis: Eukaryotic Translation Elongation (−2.91), Cap-dependent Translation Initiation (−2.74), Nonsense-Mediated Decay (−2.43) and the EIF2AK4/GCN2 response to amino acid deficiency (−2.58). The second is the dermal matrix: ECM Proteoglycans (−2.50), Extracellular Matrix Organization (−2.40), Elastic Fibre Formation (−2.34), Collagen Biosynthesis and Modifying Enzymes (−2.11) and Integrin Cell Surface Interactions (−2.01). Interestingly, the epidermal compartment moved the other way, with Keratinization and the largely overlapping Formation of the Cornified Envelope enriched (+2.00 each), the differentiation-associated transcripts CRNN and PRSS27 and the keratinocyte laminin LAMB3 induced, and the dermal laminins LAMA2 and LAMA4 reduced. The transcriptional cost of infection is therefore borne by the dermis; whether this reflects loss of fibroblasts or downregulation within surviving cells is not resolved by bulk sequencing.

### ZIKV infection induces a soluble interferon response in ALI-Skin

Although ALI-Skin does not contain professional immune cells, the upregulation of Interferon Alpha/Beta Signaling may still result in release of cytokines in an infection-dependent manner by primary epithelial cells. In order to investigate this, basal supernatants were collected at 7 dpi and profiled using a 13-plex antiviral-response multiplex immunoassay (Figure 4A). All nine analytes detectable in the linear range of the assay were higher in ZIKV-infected ALI-Skins than in UV-inactivated controls, with magnitudes of 1.25- to 1.98-fold. The largest shifts were in the interferon-associated analytes: IP-10/CXCL10 (1.98-fold), IFN-λ1/IL-29 (1.65-fold) and IFN-α2 (1.46-fold). Per-analyte comparisons are given in Supplementary Table 1. Blank-injected ALI-Skins were at or slightly below the UV-inactivated level for every analyte (0.74- to 0.93-fold), suggesting minor upregulation of cytokine release due to tissue injury and validating UV-inactivated virus injection as the more appropriate control. Because arms were compared as within-batch ratios, systematic offsets between assay lots cancel out. The response is coordinated across the panel: every analyte shifts in the same direction and weighted towards the type I/III interferon axis and its downstream chemokine rather than distributed evenly across a broad inflammatory program. The absence of any immune cell compartment in the ALI-Skin means this response cannot derive from resident or recruited myeloid cells, as would be the case in skin explants or *in viv*o, but is attributable to keratinocytes and fibroblasts alone. This is consistent with the demonstrated capacity of human dermal fibroblasts to sense flavivirus infection through TLR3, RIG-I and MDA5 to induce interferon-stimulated genes [15].

**Figure 4.**
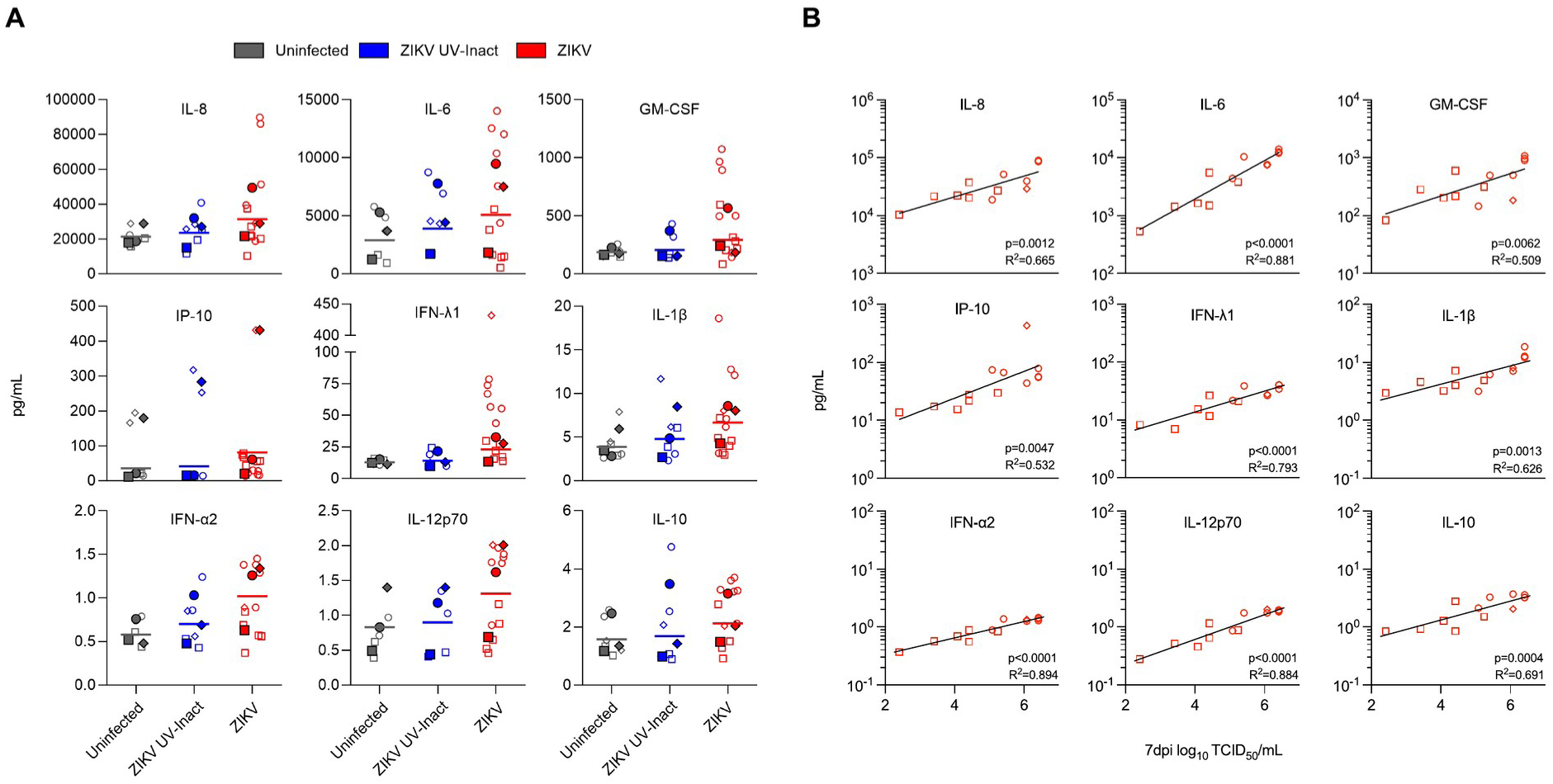
ZIKV infection induces an interferon-associated soluble response in the absence of immune cells. (A) Cytokine concentrations in basal supernatant at 7 dpi for blank (uninfected), UV-inactivated and ZIKV-infected ALI-Skins, measured by an antiviral-response multiplex immunoassay (pg/mL; linear axis scaled per analyte, with the y-axis broken in IP-10 and IFN-λ1). Open symbols, individual ALI-Skins; filled symbols, the geometric mean of the ALI-Skins of one batch; symbol shape, batch, consistent across all panels; bar, geometric mean of the batch means. n = 11–13 (ZIKV), 6 (UV-inactivated) and 5–6 (blank) ALI-Skins from three independent batches. Nine analytes: IL-8, IL-6, GM-CSF, IP-10, IFN-λ1, IL-1β, IFN-α2, IL-12p70 and IL-10. All nine were higher in ZIKV-infected than in UV-inactivated ALI-Skins (1.25- to 1.98-fold), while blank-injected ALI-Skins were at or below the UV-inactivated level for every analyte (0.74- to 0.93-fold). Per-analyte fold changes, confidence intervals and p values are given in Supplementary Table 1. (B) Cytokine concentration for the ZIKV-infected ALI-Skins in (A) plotted against the same ALI-Skin’s 7 dpi log_10_ TCID_50_/mL, with simple linear regression pooled across batches; R^2^ indicated per analyte. Each point is one ALI-Skin; symbol shape as in (A).

Consistent with the response tracking viral replication rather than the procedure, cytokine output across individual ZIKV-infected ALI-Skins scaled with the infectious titer that ALI-Skin reached at 7 dpi (Figure 4B). Simple linear regressions, pooled across ALI-Skins, gave R² of 0.51 to 0.89 across the nine analytes, highest for IFN-α2 (0.894), IL-12p70 (0.884) and IL-6 (0.881) and lowest for IP-10 (0.532) and GM-CSF (0.509). ALI-Skin therefore mounts a cytokine response whose magnitude tracks the extent of infection in the individual ALI-Skin.

### NITD008 suppresses ZIKV replication and dampens the induced cytokine response

Having established that the ALI-Skin supports productive infection and senses it, we asked whether replication could be suppressed by an antiviral delivered into the inoculation site at the moment of virus deposition. NITD008 was chosen because its pharmacological profile is a poor fit for systemic therapy and a good fit for bounded local application: it is a potent inhibitor of ZIKV and other flaviviruses in vitro and in mice, but systemic toxicity on repeat dosing ended its development [31,32]. We first confirmed activity against ZIKV infection in two-dimensional cultures of the same primary cell types used to build the ALI-Skin, keratinocytes and dermal fibroblasts (Figure S5). Virus and compound were mixed immediately before injection and delivered together as a single 25 µl dose, giving 2.5 µg NITD008 per ALI-Skin alongside 1.25 × 10⁴ PFU of ZIKV. A vehicle arm receiving virus plus DMSO, matched for final solvent concentration at 2% (v/v), controls for the NITD008 solvent. Co-injection suppressed viral replication throughout the time course (Figure 5A). Relative to the DMSO vehicle arm, NITD008 reduced infectious titer at every timepoint (*p < 0.05 at 2 dpi, ***p < 0.001 at 5 dpi, **p < 0.01 at 7 dpi), amounting to an approximately 470-fold reduction at 7 dpi. All NITD008 ALI-Skins were below the limit of detection at 2 dpi, so the difference at that timepoint is a lower bound. ZIKV alone did not differ from the vehicle at any timepoint, excluding a solvent effect and confirming reproducibility between equivalent arms. Suppression was partial rather than complete: titers in the co-injected arm rose above the limit of detection from 5 dpi, indicating that a single co-delivered dose restrains but does not abolish replication over seven days, and repeated administration would be required to maintain full virus inhibition over the infection time course.

**Figure 5.**
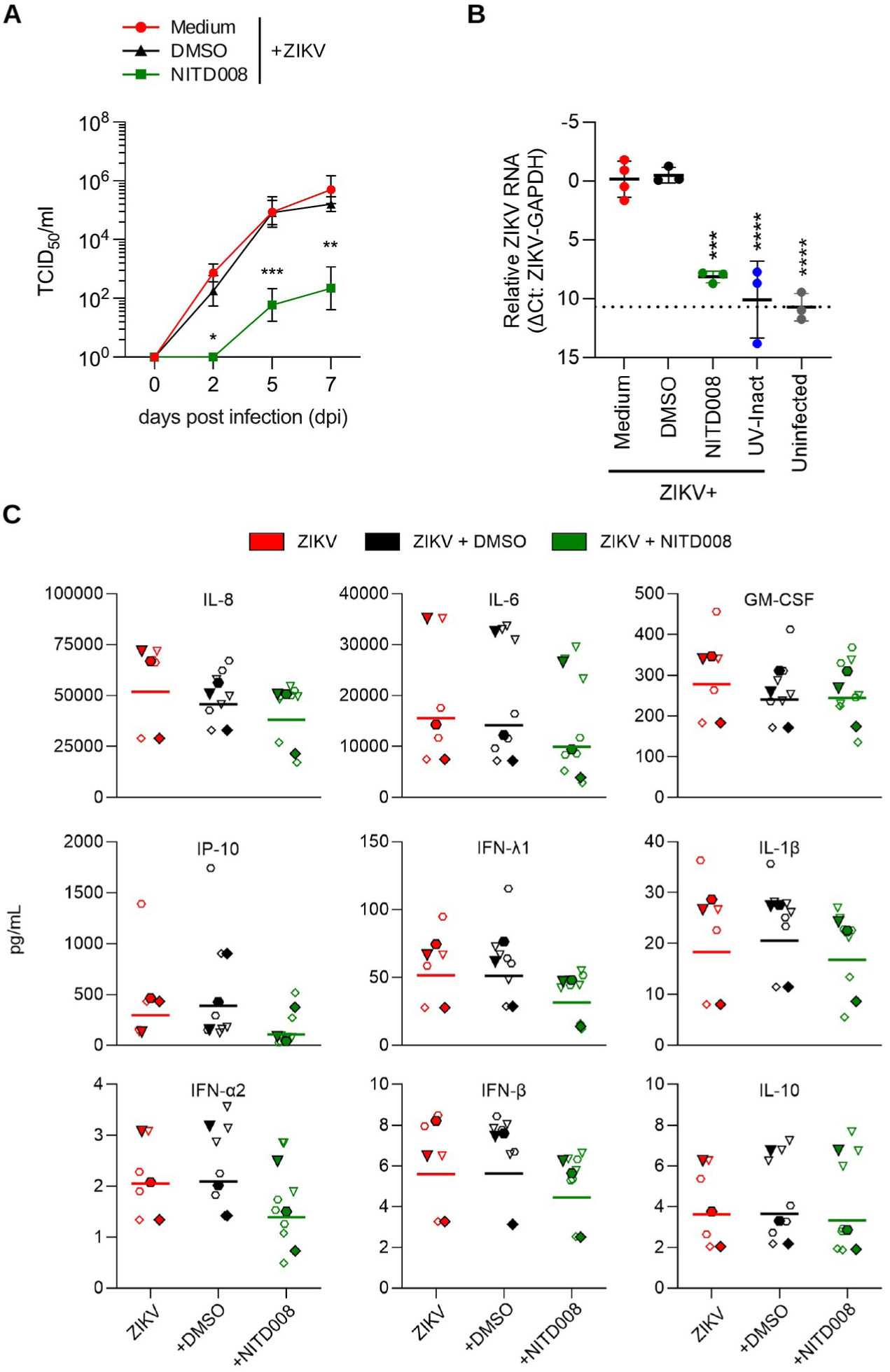
Co-injection of NITD008 suppresses ZIKV replication and the induced interferon response. (A) Infectious titer in basal supernatant over time for ZIKV, ZIKV + DMSO vehicle and ZIKV + NITD008. Points, batch means (n = 3 independent batches, 1–3 ALI-Skins per arm per batch); error bars, SEM. Samples with no cytopathic effect at the lowest dilution were assigned 0 log_10_ and plot at 10⁰; the assay reports down to 55.6 TCID_50_/mL. Two-way repeated-measures ANOVA on batch-mean log_10_ titers, matched by batch on both factors, with Dunnett’s test against vehicle within each timepoint: *p < 0.05 at 2 dpi, ***p < 0.001 at 5 dpi, **p < 0.01 at 7 dpi. All ZIKV + NITD008 ALI-Skins were below the limit of detection at 2 dpi. (B) Relative viral RNA in ALI-Skin tissue at 7 dpi by duplex RT-qPCR, as ΔCt to GAPDH (axis inverted; dotted line, mean of the blank (uninfected) arm). Points, batch means; n = 4 batches (ZIKV only) and 3 (each other arm); single run. Ordinary one-way ANOVA with Dunnett’s test vs ZIKV only: ZIKV + NITD008 ***p < 0.001; UV-inactivated and blank ****p < 0.0001. (C) Cytokine release in basal supernatant at 7 dpi for ZIKV-only, ZIKV + DMSO vehicle and ZIKV + NITD008 ALI-Skins (pg/mL; linear axis scaled per analyte). Open symbols, individual ALI-Skins; filled symbols, the geometric mean of the ALI-Skins of one batch; symbol shape, batch; bar, geometric mean of the batch means. n = 4 (ZIKV only), 7 (ZIKV + DMSO) and 7–8 (ZIKV + NITD008) ALI-Skins from three independent batches. Nine analytes as in Figure 4A, with IFN-β in place of IL-12p70. Eight of the nine were lower with NITD008 than with vehicle (0.28- to 0.91-fold; GM-CSF unchanged at 1.02-fold), and virus with vehicle was indistinguishable from virus alone for every analyte (0.77- to 1.16-fold). Per-analyte fold changes, confidence intervals and p values are given in Supplementary Table 1.

The soluble response shifted in parallel (Figure 5C). Eight of the nine analytes were lower in co-injected ALI-Skins than in the vehicle arm, by 0.28- to 0.91-fold, with GM-CSF unchanged (1.02-fold). The largest reductions were observed again in the interferon-associated analytes, IP-10/CXCL10 (0.28-fold), IFN-λ1/IL-29 (0.61-fold) and IFN-α2 (0.67-fold). IFN-β was the only analyte to reach significance individually (0.79-fold, *p < 0.05); IL-1β fell by a similar amount (0.82-fold); per-analyte comparisons are given in Supplementary Table 1. The vehicle arm was similar to virus alone for every analyte (0.77- to 1.16-fold), excluding a solvent effect on cytokine release. Both the titer and the cytokine effects are weighted towards the type I and type III interferon axis and its downstream chemokines, as expected when the cytokine signal is a readout of viral replication rather than of injection injury or compound toxicity. To confirm that suppression is measurable in the tissue itself and not only in the supernatant, RNA was extracted from ALI-Skins at 7 dpi and viral genomes quantified by duplex RT-qPCR (Figure 5B). ZIKV RNA in co-injected ALI-Skins was detected ∼8.6 cycles later than in vehicle ALI-Skins (ΔΔCt relative to GAPDH), corresponding to approximately 400-fold less viral RNA. GAPDH itself was comparable across arms, indicating that input tissue and RNA recovery were similar and that the reduction in viral RNA does not reflect loss of tissue in the co-injected arm (Figure S6). Lactate dehydrogenase (LDH) release into the basal medium did not differ significantly from the DMSO vehicle arm at 2, 5 or 7 dpi, with point estimates between 1.05- and 1.19-fold of vehicle (Figure S7B), supporting a lack of cytotoxic effects confounding the observed antiviral effect.

## Discussion

We have established an organotypic full-thickness human skin equivalent at the air–liquid interface that supports productive ZIKV replication after intradermal microinjection, senses that infection through an interferon-associated soluble response generated by keratinocytes and fibroblasts alone and permits an antiviral to be co-delivered into the inoculation site and its effect measured. The ALI-Skin is assembled from expanded primary cells, is complete within three weeks, remains viable well beyond the kinetics of a flavivirus replication cycle, and can be produced as replicate units across independently assembled batches. Taken together, these properties define an injectable human tissue platform for the earliest events of arbovirus transmission and for the preclinical evaluation of antivirals.

The value of the model is best understood relative to the current alternatives. Interferon-deficient mice are infection-permissive but immunodeficient; human skin explants are authentic but scarce, donor-variable and shorter-lived than the replication kinetics studied [23]; two-dimensional culture is reproducible but unstratified and offers no route for intradermal delivery. ALI-Skin occupies the space between: it is human, stratified, injectable, long-lived and reproducible, at the cost of cellular complexity.

This lack of cellular complexity largely concerns the absence of immune cells, a deliberate restriction of scope and a direction that further model developments can follow. Myeloid compartments can, in practice, be built into reconstructed skin: Langerhans cells and dermal dendritic cells [33], dermal-type macrophages in fibroblast-populated gels [34], MUTZ-3- and THP-1-derived surrogates [35,36], polarized M1 and M2 macrophages [37], and protocols for primary-cell versions have recently been compiled [38]. In all of these cases, the immune cells derive from unrelated blood donors or from myeloid cell lines rather than from the keratinocyte and fibroblast donors. Donor-matched material is not routinely available for commercially sourced primary skin cells, so an added myeloid compartment would be allogeneic, which adds confounding effects. Notably, DC-containing ALI-Skin would only be an approximation of native tissue, where permissive myeloid cells are largely recruited from the circulation: neutrophil influx draws them into the lesion, and neutrophil depletion or inflammasome blockade abolishes bite-mediated enhancement [12]. Reproducing that recruitment requires perfusion, and engineered human skin tissue is only beginning to be combined with mosquitoes and arboviruses. Notably, an engineered dermal microvessel-bed with primary fibroblasts and endothelial cells, which is probed by mosquitoes, has been described [39], but fully stratified myeloid-cell-containing ALI-Skins are not yet established as infection models.

Most importantly, ALI-Skin supports reproducible productive infection by ZIKV, which is itself a relevant human-pathogenic virus but further serves as model for other arboviruses, which use similar receptors. Indeed, dermal fibroblasts and keratinocytes are productively infected by ZIKV and related flaviviruses and sustain replication [15–17]. In fact, in human skin explants, keratinocytes were the earliest targets of dengue virus and accounted for the majority of infected cells over time [40], while Langerhans cells transmit virus efficiently to target cells without becoming productively infected [18]. Restricting the model to the extravascular compartment therefore isolates the local amplification step that precedes dissemination. The model therefore allows the interferon-associated response reported here to be assigned to keratinocytes and fibroblasts rather than to a myeloid source. Transcriptomic profiling of the infected ALI-Skins supports this assignment. The induced genes are almost uniformly interferon-stimulated, with the strongest enrichments in type I interferon signaling and the ISG15 antiviral machinery, so the soluble response sampled in the basal medium reflects a cell-intrinsic program in keratinocytes and fibroblasts. Not all transcriptional response is antiviral, as we also observed a reduction in transcripts associated with ECM production (i.e. fibroblast-associated), while epidermal transcripts were relatively increased. Loss of infected fibroblasts and downregulation within surviving cells would both produce this pattern, and both likely contribute: LDH release is 1.7-fold higher in infected than in UV-inactivated ALI-Skins at 7 dpi but not earlier, so some cell loss has occurred, although bulk measurements cannot apportion it.

The topical control arm is notable, because it is more informative than a negative control usually is. Virus applied to the intact surface of a mature ALI-Skin does not establish productive infection, whereas the same virus injected into the dermal compartment does. The cornified layer that forms at the air–liquid interface is therefore functionally competent as a barrier to ZIKV, which both validates the maturation window and reproduces in vitro the requirement for mechanical breach that a proboscis satisfies *in vivo*. It also implies that any site-of-bite intervention formulated for topical rather than injected delivery will have to solve a permeation problem, which is a question this platform is well suited to address in the format established for *in vitro* skin absorption testing [41]. Here, we used NITD008 as a proof of principle for the platform, as it represents a drug candidate with strong potency, but an insufficient safety margin to succeed in systemic applications. A single co-delivered dose reduced infectious titer by 2.67 log_10_ and dampened the induced interferon response, but did not abolish replication over seven days, despite a nominal tissue concentration of approximately 86 µM (2.5 µg distributed through the ∼100 mg ALI-Skin). This is not unexpected: in an unrelated system, we previously found the IC_50_ of remdesivir against SARS-CoV-2 to be approximately 70-fold higher in three-dimensional intestinal organoids (3.2 µM) than in monolayer Caco-2 cells (46 nM), indicating that two-dimensional culture can overestimate the efficacy of a given compound [42]. Several features of the present format would contribute to the same effect: the compound is delivered once into a collagen matrix from which it distributes and is cleared, rather than being held at a fixed concentration for the duration of the assay; diffusion into a stratified ALI-Skin is slower and less uniform than exposure in a monolayer; and the activity of a nucleoside analog depends on intracellular phosphorylation, which need not be equivalent in proliferating monolayers and in differentiated tissue.

Several limitations constrain the present study. Cytokine profiling rests on a small number of independently assembled batches, and ALI-Skins within a batch are not statistically independent. The model contains no vasculature and no lymphatic drainage, so it reports local replication without the dissemination step that determines outcome *in vivo*. Finally, virus was delivered by needle in defined medium, without mosquito saliva, whose immunomodulatory components substantially alter the bite-site environment. Each of these points is tractable within the system and the purpose of establishing the model is to make these comparisons possible; the present work shows that the platform supports infection, reports on it, and responds to intervention, enabling broader future studies to optimize these interventions.

## Conclusion

We have established a reproducible, full-thickness human skin equivalent that contains an intact cornified layer, supports productive ZIKV replication after injection, reports on this infection through a resident-cell interferon response, and responds to a locally co-delivered antiviral. Its advantages over the systems it complements are deliberate. It is human and immunologically defined, reproducible across independently assembled batches, viable for weeks rather than days, and retains stratified architecture, a functional barrier, and the possibility of intradermal delivery. Because it requires neither animals nor fresh surgical tissue, it is also in keeping with the regulatory momentum behind reconstructed human skin as a replacement for animal testing, and with the broader shift toward human-relevant models of viral pathogenesis and antiviral discovery [43]. The platform is intended to address therapeutic questions that the bite site poses but that existing systems cannot easily resolve: do systemically or locally administered antivirals suppress infection at this earliest site of infection? Because virus injection can be combined with defined effectors applied apically or in the basal medium, the same format may also enable evaluation of whether infection- or vaccination-induced neutralizing antibodies are able to restrict infection in skin and thereby are likely to reduce disease and spread. Incorporation of immune cells, co-injection of mosquito saliva, and extension of the system to further arboviruses such as Dengue and Chikungunya virus are the natural next steps. By making these comparisons possible in reproducible human tissue, the model opens the earliest and most tractable window of arbovirus transmission to controlled experimental and preclinical study.

## Experimental Section

### Cell culture

Primary normal human epidermal keratinocytes (NHEK; juvenile; CELLnTEC, Bern, Switzerland) and primary human dermal fibroblasts (HDF; juvenile; CELLnTEC, Bern, Switzerland) were obtained from CELLnTEC. Individual cell lots were used across batches as available. Both cell types are supplied as anonymized material. NHEK were expanded in CnT-NX-EX Epithelial Extended Proliferation Medium (CELLnTEC) and used up to passage 10, and were detached for subculture using 0.05% trypsin–0.02% EDTA (PAN-Biotech, Aidenbach, Germany). HDF were cultured in Human Fibroblast Expansion Basal Medium supplemented with Low Serum Growth Supplement (LSGS; both Thermo Fisher Scientific), used up to passage 5, and detached using Accutase. Both cell types were maintained at 37 °C in a humidified atmosphere with 5% CO₂, routinely expanded in T75 flasks, and transferred to T175 flasks for expansion immediately prior to seeding into ALI-Skins. Vero E6 cells (ATCC), used below passage 20, were cultured in DMEM supplemented with 2.5% (v/v) heat-inactivated FCS, 2 mM L-glutamine, 1 mM sodium pyruvate, 1× non-essential amino acids, 100 units/ml penicillin and 100 µg/ml streptomycin, and maintained at 37 °C in a humidified atmosphere containing 5% CO₂. Cells were regularly tested for mycoplasma contamination. C6/36 Aedes albopictus cells, used for production of insect-cell-derived ZIKV stocks, were cultured in MEM supplemented with 10% (v/v) heat-inactivated FCS, 1 mM sodium pyruvate, 1x non-essential amino acids, 100 units/ml penicillin and 100 µg/ml streptomycin, 1x Glutamax and 25 mM HEPES at 28 °C and 5% CO_2_. The C6/36 cells were kindly provided by Christine Goffinet (Liverpool School of Tropical Medicine).

### ZIKV virus stock generation

ZIKV stocks were produced by propagation on Vero E6 or C6/36 cells. Subconfluent cells were inoculated with virus in 5 ml of culture medium and incubated for 2 h, after which medium containing 10–25 mM HEPES was added to bring the total volume to 40 ml. Cultures were monitored for cytopathic effects over 3–5 days. Virus-containing supernatants were clarified by centrifugation for 3 min at 325 × g to remove cellular debris, aliquoted, and stored at −80 °C. Infectious titers of the resulting stocks were determined by endpoint titration (TCID_50_).

### Differentiation of ALI-Skins from primary human skin cells

Full-thickness skin equivalents were assembled in 12-well PET inserts (0.4 µm pore; Sarstedt, Nümbrecht, Germany) broadly as described by Tham et al. [44] with the modifications noted below. Each ALI-Skin comprised an acellular chitosan–collagen base (to limit gel contraction), a fibroblast-populated collagen dermal layer, and a keratinocyte epidermis stratified at the air–liquid interface (ALI). Primary human dermal fibroblasts (HDF; passage ≤5) and normal human epidermal keratinocytes (NHEK; passage ≤10) were expanded as described above. Rat-tail collagen type I (Corning, NY, USA) was used at 4.0 mg/ml in both gel layers; a 10× reconstitution buffer and 20 mg/ml chitosan (in 1% v/v acetic acid) were prepared and sterile-filtered (0.22 µm) in advance. All gel components were kept on ice. For the base, 10× DMEM, 10× reconstitution buffer and water were combined, followed by collagen then chitosan, and neutralized to the phenol-red endpoint with 1 N NaOH (final: 4.0 mg/ml collagen, 2.5 mg/ml chitosan). 250 µl was dispensed per insert and set at 37 °C for 30 to 60 min. The dermal layer was prepared identically without chitosan, with HDF resuspended in the buffer/DMEM mixture at 187,500 cells per insert before collagen and NaOH addition; 500 µl was layered onto the base, gelled (37 °C, 30 to 60 min), then cultured submerged overnight in HDF medium (2 ml basal, 500 µl apical).

The next day, NHEK were seeded at 250,000 cells per insert in Keratinocyte Growth Medium 2 (PromoCell, Heidelberg, Germany; seeding day only), applied in 100 µl onto 100 µl of fresh medium already on the dermal surface (200 µl apical total). ALI-Skins were incubated (37 °C, 30 min) with periodic rocking to distribute cells, then topped up (2 ml basal, 300 µl apical) and cultured submerged overnight. The following day, medium was aspirated and ALI-Skins were raised to ALI with 1.2 ml full-thickness airlift medium (CnT-PR-FTAL5; CELLnTEC) in the basal compartment only. Airlift medium was refreshed every 2–3 days; ALI-Skins reached morphological maturity by day 12 post-airlift.

### Infection of ALI-Skins

ALI-Skins were infected at day 14 post-airlift. On the day of infection ALI-Skins were transferred to a biosafety level 2 facility for all subsequent steps. Infections were performed with ZIKV strain FB-GWUH-2016, isolated from the brain of a fetus with severe cerebral abnormalities [45] and kindly provided by Olli Vapalahti (University of Helsinki), propagated either in Vero E6 cells or in C6/36 Aedes albopictus cells as described above. Inoculum and treatment solutions were prepared fresh on the day of infection. Virus stocks were diluted in the medium corresponding to their production system: C6/36 culture medium (MEM; Gibco, Thermo Fisher Scientific, supplemented with 10% FCS, 1× non-essential amino acids, 1× sodium pyruvate, 1% penicillin–streptomycin, 1x Glutamax and 25 mM HEPES) for insect-cell-derived stocks, or Vero culture medium (DMEM; Gibco, Thermo Fisher Scientific, supplemented with 2% FCS, 1× non-essential amino acids, 1× sodium pyruvate, 1% penicillin–streptomycin and 2 mM L-glutamine) for Vero-derived stocks. A 2× virus working stock (1×10⁶ PFU/ml) was prepared from the ZIKV stock by dilution in medium, and a 1× virus working stock (5×10⁵ PFU/ml) was prepared in parallel for virus-only conditions. NITD008 (from a 5 mg/ml stock in DMSO) was diluted in PBS to a 0.2 mg/ml working solution containing 4% (v/v) DMSO, then combined 1:1 with the 2× virus working stock to yield a co-injection solution of 5×10⁵ PFU/ml ZIKV and 0.1 mg/ml NITD008 (2.5 µg per 25 µl injection) in 2% (v/v) DMSO. A vehicle control was prepared identically by diluting neat DMSO in PBS to 4% (v/v), matching the DMSO content of the NITD008 working solution, and combining it 1:1 with the 2× virus working stock, giving a final concentration of 2% (v/v) DMSO. A UV-inactivated virus control was generated by exposing 200–300 µl of the 1× virus working stock to UV light in the biosafety cabinet for 1 h. All prepared solutions were held at 4 °C until injection. A mature ALI-Skin weighs approximately 100 mg, so the 2.5 µg NITD008 delivered per ALI-Skin corresponds to a tissue-equivalent dose of approximately 25 mg/kg, matching the dose used systemically in mice [46]. Each ALI-Skin received a single 25 µl injection of one of five solutions: medium alone (blank), 1× virus, UV-inactivated virus, virus plus NITD008 (co-injection), or virus plus vehicle. All ALI-Skins injected with live or UV-inactivated virus received 1.25×10⁴ PFU per ALI-Skin. The injected dose (1.25 × 10⁴ PFU per ALI-Skin) was established in a pilot titration in which tenfold serial dilutions of the ZIKV stock were injected and titers followed over time (Figure S3). A 1:10 dilution gave sustained productive infection, whereas undiluted virus produced a higher early peak that was not maintained and more dilute inocula (≥1:100) did not sustain infection; the 1:10 condition was therefore used throughout. This dose also lies within the 10⁴–10⁶ PFU that mosquitoes inoculate into the skin extravascularly as they probe and feed [11], supporting it as a realistic bite-equivalent inoculum. For each injection, 25 µl of the respective solution was dispensed onto parafilm, drawn into a TSK Invisible Needle (TSK Laboratory, Tochigi, Japan; 0.2 mm outer diameter, specified by the manufacturer as 14% thinner than a 33 G needle), fitted to a 1 ml Injekt-F syringe (B. Braun), and delivered into the ALI-Skin via 3–4 insertions. Needles were discarded into a sharps container after each injection. For the topical-application control, the same 25 µl volume of 1× virus working stock (1.25 × 10⁴ PFU) was pipetted directly onto the intact surface of the ALI-Skin instead of being injected; residual apical liquid was removed with a pipette tip after 4 h.

Injected ALI-Skins were incubated at 37 °C and 5% CO₂ for 4 h. Each insert was then washed by sequential immersion in three wells containing 3 ml PBS, residual apical liquid was removed with a pipette tip, and ALI-Skins were transferred to a fresh 12-well plate containing 1.2 ml airlift medium in the basal compartment. After a further 30–60 min at 37 °C, the 0 dpi supernatant was sampled by removing 600 µl of basal medium and replacing it with 600 µl fresh airlift medium. Basal medium was subsequently harvested in full (1.2 ml) and replaced with an equal volume of fresh airlift medium at 2, 5 and 7 dpi. Supernatants were stored at −80 °C until analysis by TCID_50_ and qRT-PCR. At 7 dpi, ALI-Skins were processed for downstream analysis (e.g., 4% PFA fixation or RNA extraction) as described below.

### qRT-PCR for viral RNA

Viral genome equivalents were determined by one-step RT-qPCR following an established protocol. Viral RNA was extracted from cell-culture supernatants using the QIAamp Viral RNA Mini Kit (QIAGEN) according to the manufacturer’s spin protocol. Briefly, 140 µl of supernatant (aliquoted and stored at −80 °C, thawed once) was lysed in 560 µl Buffer AVL containing carrier RNA, and RNA was eluted in 60 µl Buffer AVE. A 5 µl aliquot of the eluate served as template in a 20 µl reaction consisting of TaqMan Fast Virus 1-Step Master Mix, the forward and reverse primers ZIKV-RKI-F and ZIKV-RKI-R (8 pmol each), the ZIKV-RKI-S probe (3 pmol), and DEPC-treated water; each sample was measured in duplicate. Amplification was carried out on a StepOnePlus instrument (Applied Biosystems, Thermo Fisher Scientific) under the following cycling program: 5 min at 50 °C for reverse transcription, 20 s at 95 °C for RT inactivation and initial denaturation, followed by 50 cycles of 3 s at 95 °C and 30 s at 60 °C. Absolute quantification relied on synthetic ZIKV RNA (ATCC VR-3252SD), which was first used to assign genome copy numbers to a reference virus stock. This stock was then used as an indirect standard and extracted with the QIAamp Viral RNA Mini Kit in parallel with the samples.

### Endpoint titration for determination of infectious titer (TCID_50_)

Infectious virus titers were determined as the 50% tissue culture infectious dose (TCID_50_) by endpoint titration on Vero E6 cells. One day prior to titration, Vero E6 cells were seeded in flat-bottom 96-well plates at 6,000 cells per well in 100 µl medium and allowed to attach overnight. On the day of titration, 62 µl of medium was added to each well (162 µl per well) prior to sample addition. Supernatants (thawed once from −80 °C) were serially diluted in a separate U-bottom 96-well plate. For each sample, 100 µl of undiluted supernatant was placed in the first column and 90 µl of medium was dispensed into the remaining wells; ten-fold serial dilutions were then performed across the plate by transferring 10 µl stepwise from column 1 through column 10, changing tips at each step. The final two columns received medium only as uninfected controls. From this series, 18 µl of each dilution was transferred onto the prepared Vero E6 cells (final well volume 180 µl), giving final on-plate dilutions of 1:10¹ to 1:10¹⁰ with four replicate wells per dilution. Plates were incubated for 7 days and scored for cytopathic effect (CPE) by light microscopy. Infectious titers (TCID_50_/ml) were calculated according to the method of Reed and Muench [47].

### LEGENDplex

Secreted cytokines in basal medium supernatants collected from ALI-Skins at 7 dpi were quantified using the LEGENDplex Human Anti-Virus Response Panel 1 (13-plex) (BioLegend, San Diego, CA, USA), which simultaneously measures IFN-α2, IFN-β, IFN-γ, IFN-λ1, IFN-λ2/3, IL-1β, IL-6, IL-8 (CXCL8), IL-10, IL-12p70, TNF-α, CXCL10 (IP-10) and GM-CSF.

Supernatants were aliquoted and frozen immediately after collection and dedicated aliquots were used for this assay, ensuring each was thawed only once. The assay was performed according to the manufacturer’s instructions using a V-bottom plate (Sarstedt), with wash steps carried out by centrifugation. Each sample was assayed both neat and at a 1:10 dilution, the latter prepared prior to the addition of assay buffer and capture beads. All samples were run in singlicate with standards run in duplicate. Standards supplied with the kit were included in each run to generate analyte-specific standard curves. Samples were acquired on a CytoFLEX LX flow cytometer (Beckman Coulter, Brea, CA, USA) following the gating and instrument-setup guidance provided with the kit. Data were analyzed using the cloud-based LEGENDplex Qognit Data Analysis Software (BioLegend) after manual gating of the bead populations.

### Cytotoxicity assessment

Cytotoxicity was assessed by measuring lactate dehydrogenase (LDH) release into the basolateral medium using the Cytotoxicity Detection Kit (LDH) (Roche Diagnostics, Mannheim, Germany) according to the manufacturer’s instructions. Basolateral supernatants collected at each timepoint, together with cell-free airlift medium as a background control, were thawed, combined with freshly prepared reaction mixture and incubated for 30 min at room temperature in the dark before the reaction was stopped. Absorbance was measured at 490-492 nm on a Synergy H1 plate reader using Gen5 software (BioTek Instruments, Winooski, VT, USA).

For each experiment, the 0 dpi reading of each arm was subtracted from its 2, 5 and 7 dpi readings as background; because the inoculum contacts the tissue for only ∼30 min at 0 dpi, this timepoint approximates background release. As the air–liquid interface format does not permit a valid maximum-release (fully lysed) control, background-subtracted values are reported as fold change over the blank arm of the same batch (Figure S7A, B) rather than as percentage cytotoxicity. Values were averaged across the ALI-Skins of each arm within a batch, and these batch means were averaged across batches; data are presented as mean ± SEM, where n is the number of independent batches. Data are shown for 2, 5 and 7 dpi.

### Cryosectioning

At 7 dpi, the endpoint of each infection experiment, ALI-Skins used for immunofluorescence staining were fixed in situ by adding 4% (w/v) paraformaldehyde in PBS directly to the ALI-Skin (2 ml into the well and 1 ml into the insert) and incubating for 30 min at room temperature to fix the tissue and inactivate residual virus. ALI-Skins were then rinsed in PBS and transferred to a fresh 12-well plate for cryoprotection in 30% (w/v) sucrose in PBS (2 ml in the well, 1 ml in the insert) overnight at 4 °C. The following day, each ALI-Skin was removed directly from the sucrose solution, excised from the insert membrane and bisected. To capture the full epidermal–dermal architecture in cross-section, the two halves were oriented vertically, standing on their cut edge, at the base of a cryomold (15 x 15 x 15 mm, Sakura) that had been pre-filled with OCT compound Tissue-Tek (Sakura). Blocks were flash-frozen by floating the cryomold on a slurry of dry ice and 100% ethanol, taking care to prevent ethanol from running over the edge onto the OCT. Once the entire block was frozen, it was wrapped in aluminum foil and stored at −80 °C until sectioning. Sections were cut on a Leica CM1950 cryostat (Leica Biosystems, Nussloch, Germany) with the chamber temperature set to −20 °C and the specimen holder to −18 °C. Sections of 10–20 µm were collected on Superfrost Plus slides (VWR), placed in a slide holder and stored at −80 °C until staining.

### Immunofluorescence Staining

Cryosections were removed from −80 °C storage, thawed and air-dried for approximately 10 min, and washed once for 10 min in PBS containing 0.05% (v/v) Tween-20 (PBS-T). A hydrophobic barrier was drawn around each section with a PAP pen, and sections were washed a further two times for 10 min in PBS-T additionally containing 0.025% (v/v) Triton X-100 to permeabilize the tissue. Non-specific binding was blocked for 1–2 h at room temperature in blocking buffer (10% (v/v) fetal calf serum, 1% (w/v) BSA in TBS-T), applying 200–500 µl per slide. Sections were then incubated overnight at 4 °C in a humidified chamber with a primary antibody cocktail diluted in TBS containing 1% (w/v) BSA (approximately 380 µl per slide); all primary antibodies and dilutions are listed in Table 1.

**Table 1.** Primary antibodies used for immunofluorescence staining.

| **Target** | **Supplier (Cat. #)** | **Host species** | **Dilution** |
|---|---|---|---|
| Filaggrin | BioLegend (905804) | Rabbit | 1:100 |
| Cytokeratin 14 (CK14) | Abcam, Cambridge, UK (ab181595) | Rabbit | 1:1000 |
| Vimentin | Thermo Fisher (PA1-16759) | Chicken | 1:200 |
| ZIKV NS5 | GeneTex, Irvine, CA, USA (GTX133312) | Rabbit | 1:200 |
| Ki-67 | Thermo Fisher (53-5698-80) | Rat | 1:100 |

The following day, sections were washed three times for 10 min in PBS-T and incubated for 1 h at room temperature in a humidified, light-protected chamber with the corresponding fluorophore-conjugated secondary antibodies together with Hoechst 33342 (1:2000) for nuclear counterstaining (Table 2). After three further 10-min washes in PBS-T in the dark, slides were briefly air-dried and mounted in FluorSave reagent (Merck Millipore). Mounted slides were allowed to dry for at least 1 h at room temperature in the dark and were then either imaged directly or stored at room temperature protected from light until microscopy.

**Table 2.** Secondary antibodies and nuclear stain used for immunofluorescence staining.

| **Reagent** | **Supplier (Cat. #)** | **Host species** | **Conjugate** | **Dilution** | **Used for** |
|---|---|---|---|---|---|
| Goat anti-rabbit IgG | Thermo Fisher (A11011) | Goat | Alexa Fluor 568 | 1:1000 | Rabbit primaries: CK14, filaggrin |
| Goat anti-chicken IgG | Thermo Fisher (A21449) | Goat | Alexa Fluor 647 | 1:1000 | Chicken primary: vimentin |
| Hoechst 33342 | — | — | — | 1:2000 | Nuclear counterstain |
| Goat anti-rabbit IgG | Thermo Fisher (A21245) | Goat | Alexa Fluor 647 | 1:1000 | Rabbit primary: ZIKV NS5 |

### HE Staining

Hematoxylin and eosin (H&E) staining was performed using the H&E fast staining kit (Carl Roth, Karlsruhe, Germany) according to the manufacturer’s instructions. As cryosections were used, no deparaffinization was required. Slides were removed from −80 °C storage, air-dried and briefly rinsed in distilled water. Sections were stained in H&E solution 1 (modified hematoxylin) for 6 min, rinsed in tap water for 10 s, differentiated in 0.1% (v/v) hydrochloric acid for 10 s and blued under running tap water for 6 min. Sections were then counterstained in H&E solution 2 (modified eosin-G) for 30 s and rinsed under running tap water for 30 s. Finally, sections were dehydrated through an ascending ethanol series, cleared in xylene and mounted with a non-aqueous mounting medium.

### Immunohistochemistry

Immunostaining of formalin-fixed and paraffin-embedded tissue was carried out on paraffin sections (4 μm) using the avidin-biotin-complex method and applying the K005 AP/RED Detection System (Dako, Glostrup, Denmark) according to standard methods [48]. The primary antibodies used were the monoclonal rabbit antibodies TIM-1 (clone E1R9N, Cell Signaling, Danvers, MA, USA, dilution 1:50) and AXL (clone C89E7, Cell Signaling, Danvers, MA, USA, dilution 1:50).

### RNA Extraction from ALI-Skins

Total RNA was extracted from ALI-Skins at 7 dpi using the Direct-zol RNA Miniprep kit (Zymo Research, Irvine, CA, USA). At the experimental endpoint, ALI-Skins were excised from the inserts and the chitosan base layer was removed as completely as possible, with the skin peeled away from it where feasible. Each ALI-Skin was transferred to a well of a 6-well plate containing 1 ml TRI Reagent and minced with a scalpel and forceps. The homogenate and tissue fragments were transferred into a 1.5 ml tube using a wide-bore pipette tip (a 1000 µl tip with the end cut off). On ice, the sample was further homogenized by probe sonication at 30% amplitude on a Fisher Scientific FB120 probe sonicator for a total of 30 s of active sonication (cycles of 5 s on/15 s off; approximately 2 min total), then incubated for 5 min at room temperature. For phase separation, 200 µl chloroform was added, the sample was vortexed, incubated for 10 min at room temperature and centrifuged at 12,000 × g for 10 min at 4 °C. The upper aqueous phase (approximately 400–500 µl) was transferred to a fresh 1.5 ml tube, mixed with an equal volume of 100% ethanol and processed on the Direct-zol spin column according to the manufacturer’s instructions, including on-column DNase I treatment. RNA was eluted in 25 µl nuclease-free water.

### Duplex RT-qPCR for viral RNA in tissue

Viral RNA in tissue was quantified by one-step duplex RT-qPCR directly from the RNA eluates described above, using the Luna Universal Probe One-Step RT-qPCR kit (New England Biolabs, Ipswich, MA, USA). ZIKV RNA was detected with the RKI primer/probe set (FAM-labeled probe), and human GAPDH was co-amplified in the same reaction as an internal reference using the Human GAPDH (GAPD) Endogenous Control assay (VIC/TAMRA, primer-limited; Thermo Fisher). Each 20 µl reaction contained 1× Luna Universal Probe One-Step Reaction Mix, 1× Luna WarmStart RT Enzyme Mix, 1× GAPDH endogenous control, 400 nM of each ZIKV primer and 200 nM ZIKV probe (Table 3), and 5 µl of RNA template.

**Table 3.**
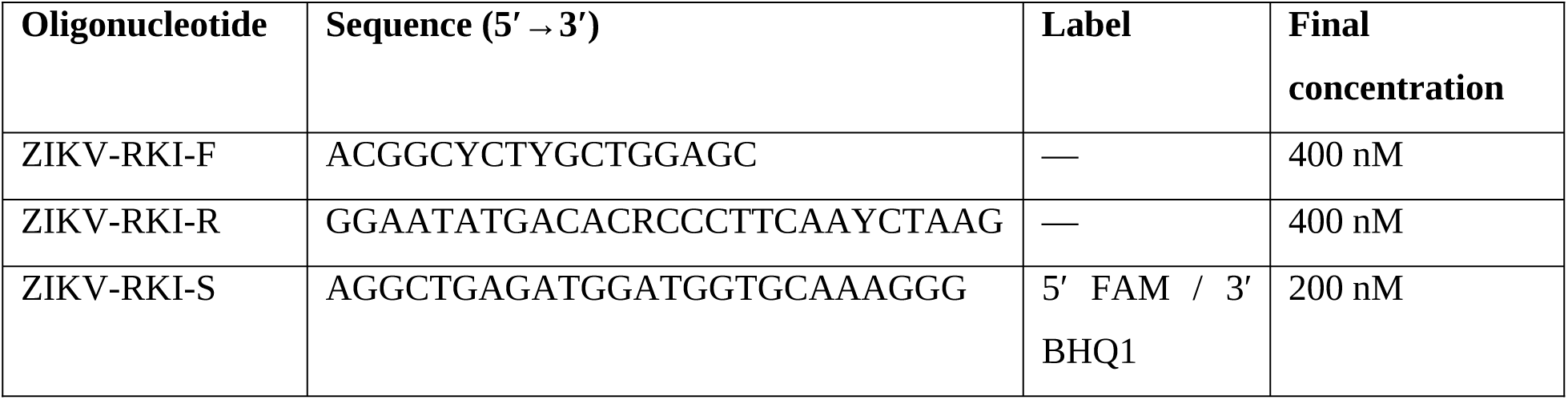
ZIKV primers and probe.

Reactions were run on a StepOnePlus Real-Time PCR System (Applied Biosystems) in fast mode with the following cycling conditions: reverse transcription at 55 °C for 10 min, initial denaturation at 95 °C for 1 min, and 40 cycles of 95 °C for 10 s and 60 °C for 30 s. Relative viral RNA levels were expressed as the ΔCt between ZIKV and the GAPDH endogenous control of the same sample (ΔCt = Ct[ZIKV] − Ct[GAPDH]).

### RNA sequencing and differential expression analysis

RNA integrity was assessed before submission using RNA ScreenTape (Agilent Technologies, Santa Clara, CA, USA; cat. no. 5067-5576) and RNA ScreenTape sample buffer (cat. no. 5067-5577) on an Agilent TapeStation system. One microliter of eluted RNA was combined with 5 µl sample buffer in a PCR tube; 1 µl RNA ScreenTape ladder (cat. no. 5067-5578) was prepared identically. Samples were vortexed for 1 min at 2000 rpm, centrifuged briefly, denatured at 72 °C for 3 min in a thermal cycler, cooled on ice for 2 min, centrifuged again and loaded. All five standard-input samples had an RNA integrity number above 6. Total RNA from ALI-Skins, extracted as described above, was used for RNA sequencing. Libraries were prepared and sequenced by Plasmidsaurus using a 3′ end counting protocol with unique molecular identifiers and Illumina (San Diego, CA, USA) short-read sequencing, and reads were aligned to GRCh38 supplemented with the ZIKV genome (GenBank KU870645, strain FB-GWUH-2016) and ERCC spike-in sequences. Reads were processed with the Plasmidsaurus RNA-seq pipeline v1.0: quality filtering with fastp v0.24.0 (poly-X and 3′ quality trimming, minimum Phred 15, minimum length 25 bp), alignment with STAR v2.7.11b, coordinate sorting with samtools v1.21, UMI-based deduplication with UMIcollapse v1.1.0 using directional clustering, and gene-level quantification with featureCounts (subread v2.1.1) using strand-specific counting over exons and 3′ UTRs grouped by gene_id, a minimum overlap fraction of 0.1, minimum mapping quality 1 and fractional assignment of multi-mapping reads. Quality metrics were aggregated with RustQC v0.2.1 and MultiQC v1.33. Differential expression between ZIKV and UV-inactivated ALI-Skins was tested with DESeq2 (pydeseq2 v0.7.0) using the design ∼ condition across 16,719 expressed host genes (≥ 10 counts in ≥ 2 samples), applying the Wald test with Benjamini–Hochberg correction; genes with q < 0.05 were considered differentially expressed. One UV-inactivated control library had lower input RNA concentration (0.40 ng/µl) and sequencing depth (0.96 million UMI-deduplicated host counts versus 8.90–10.07 million in the other five libraries). Because coverage remained sufficient (15,662 of 16,719 expressed host genes detected), this sample was retained in the primary analysis. Excluding it in a sensitivity check gave concordant fold changes across all 108 differentially expressed genes (r = 0.997, 100% directional agreement). Pathway enrichment used preranked gene set enrichment analysis (gseapy v1.3.2) with genes ranked by the DESeq2 Wald statistic (14,788 unique gene symbols), 1,000 permutations and seed 42, against Reactome_Pathways_2024. Pathways shown in Figure 3B are selected non-redundant representatives reaching q < 0.05 in the primary analysis; all 118 significant Reactome terms are given in Supplementary Table 2.

### Antiviral compounds

NITD008 (Merck, Darmstadt, Germany) was dissolved in DMSO to a stock concentration of 5 mg/ml and stored at -20 °C. Chloroquine diphosphate (Merck) was dissolved in water to a stock concentration of 25 mM and stored at -20 °C. Ribavirin (Merck) was dissolved in water to a stock concentration of 10 mg/ml (41 mM) and stored at 4 °C.

### Antiviral activity in two-dimensional primary cell culture

Antiviral activity against ZIKV was screened in two-dimensional primary cell culture using normal human epidermal keratinocytes (NHEK) and human dermal fibroblasts (HDF). NHEK were maintained in Keratinocyte Growth Medium 2 (PromoCell) and HDF in Medium 106 (basal medium for human fibroblasts; Gibco, cat. no. M106500) supplemented with Low Serum Growth Supplement (LSGS). One day prior to infection, cells were seeded in 96-well plates at 6,000 cells per well in 100 µl of the respective medium.

On the day of infection, 40 µl of medium was removed from each well, leaving 60 µl on the cells. Compounds were serially titrated two-fold in PBS, and 20 µl of each dilution was added to the cells in triplicate, giving final on-cell concentration ranges of 20–0.01 µM for NITD008 (identical for both cell types), 200–0.1 µM for chloroquine and 4000–1 µM for ribavirin. Cells were subsequently infected with ZIKV strain MR766 at an MOI of 20 (HDF) or 25 (NHEK) and incubated for 2 days.

Two days post-infection, infection rates were determined using a cell-based ZIKV immunodetection assay, as previously described [49]. Cells were washed with PBS and fixed with 4% paraformaldehyde for 20 min at room temperature, then permeabilized with cold methanol for 5 min at 4 °C and washed with PBS. Cells were incubated with mouse anti-flavivirus antibody 4G2 (1:10,000; Absolute Antibody, cat. no. Ab00230-2.0; mouse IgG2a format) in antibody buffer (PBS with 10% FCS and 0.3% Tween-20) for 1 h at 37 °C, washed three times with washing buffer (PBS with 0.3% Tween-20), and incubated with an HRP-conjugated anti-mouse secondary antibody (1:20,000; Thermo Fisher Scientific) for 1 h at 37 °C. After four washes, TMB peroxidase substrate was added; after 5 min at room temperature the reaction was stopped with 0.5 M sulfuric acid, and absorbance was measured at 450 nm with baseline correction at 650 nm on a Vmax microplate reader (Molecular Devices). Values were corrected for the background signal of uninfected cells.

Compound cytotoxicity was assessed in parallel on separate, uninfected plates. Cells were seeded and treated with the same concentration series, and viability was measured after 2 days using the CellTiter-Glo Luminescent Cell Viability Assay (Promega, Madison, WI, USA) according to the manufacturer’s instructions. Luminescence was corrected against cell-free blank wells and normalized to untreated cells. Viability curves are plotted on the same axes as the infection data in Figure S5.

### TIM and AXL expression by flow cytometry

Surface expression of the phosphatidylserine receptors TIM-1 and AXL was assessed by flow cytometry on primary NHEK and HDF maintained in two-dimensional culture. Cells were detached with 0.25% trypsin, resuspended in culture medium, pelleted and resuspended in cold FACS buffer, and 20,000 cells were aliquoted per well of a V-bottom plate. Cells were pelleted (300 × g, 5 min), rinsed once in cold FACS buffer, and stained with PE-conjugated anti-human TIM-1 (CD365; BioLegend, cat. 353904) or anti-human AXL (clone DS7HAXL; Thermo Fisher, cat. 12-1087-42), each with its matched PE mouse IgG1, κ isotype control (BioLegend cat. 400114; Thermo Fisher cat. 12-4714-82). Antibodies were titrated over a two-fold dilution series in 100 µL (TIM-1 and isotype, 0.03–2 µg per well; AXL and isotype, 0.003–0.2 µg per well); Figure S2 shows the highest concentration of each. Cells were stained in the dark at 4 °C for 30 min, washed three times in cold FACS buffer (100 µL; 300 × g, 5 min), fixed in 4% paraformaldehyde for 20 min, and resuspended in FACS buffer. Data were acquired on a CytoFLEX LX flow cytometer (Beckman Coulter) with CytExpert 2.7 software; histograms are normalized to mode (n = 1).

### Image acquisition and analysis

H&E–stained sections were imaged in brightfield on a Keyence BZ-X810 microscope (Keyence, Osaka, Japan) using the 20× and 40× objectives. Immunofluorescence sections were imaged by confocal laser-scanning microscopy on a Leica TCS SP8 confocal system built on a DMi8 inverted stand using the 20× and 63× objectives and LAS X software (version 3.5.7.23225). Three fields were imaged per staining with the exception of the blank control, which was acquired as a single optical plane. Acquisition settings were held constant across compared conditions, and any post-acquisition processing was applied identically to all images.

### Statistical analyses

All experiments were performed on independently assembled batches, each derived from a separate tissue preparation. ALI-Skin values were averaged within a batch and the batch was the unit of replication, so reported n values refer to batches and are stated for each panel in the figure legends. A batch denotes one independent differentiation run: the set of ALI-Skins (typically 10– 12) assembled together from a single pair of HDF and NHEK flasks over the three days to airlift. Batches differed in cell lot, passage and differentiation run (see Cell culture), and ALI-Skins within a batch, sharing one cell preparation, are not independent. Analyses were performed in GraphPad Prism 11.0.2. Infectious titers are reported as log_10_ TCID_50_/mL, with samples showing no cytopathic effect assigned 0 log_10_ TCID_50_/mL (limit of detection 55.6 TCID_50_/mL); the titer time course (Figure 5A) was compared by two-way repeated-measures ANOVA matched by batch, with Dunnett’s test against the DMSO vehicle arm. Cytokine concentrations were summarized as geometric means per batch and arms were compared by ratio paired t-tests without correction for multiple comparisons; per-analyte fold changes, 95% confidence intervals and p values are given in Supplementary Table 1. Tissue viral RNA (Figure 5B) was compared by one-way ANOVA with Dunnett’s test against the ZIKV-only arm, and LDH release by ratio paired t-tests between the two injected arms at each timepoint. Cytokine–titer relationships (Figure 4B, R^2^ from simple linear regression) and the four-parameter dose–response fits (Figure S5, least squares with profile-likelihood intervals) are descriptive and were not hypothesis-tested. Two-dimensional assay data are mean ± SD of triplicate wells from a single experiment and were not tested.

Asterisks denote *p < 0.05, **p < 0.01, ***p < 0.001 and ****p < 0.0001; comparisons carrying no asterisk were not significant. The test and comparator for each panel are stated in the corresponding figure legend.

### Use of generative artificial intelligence

Generative artificial intelligence tools (Google Gemini Neon and Anthropic Claude Opus 5) were used to improve the wording of the manuscript and to support literature searches. No part of the data, figures or analyses was generated by these tools. The authors reviewed and verified all text and references and take full responsibility for the content of the manuscript.

## Supporting Information

Supporting Information (Figures S1–S7 and Supplementary Tables 1–2) is available as a separate file.

## Declarations

### Author Contributions

R.G. conceived the project, designed experiments, drafted the manuscript together with A.J.A., and supervised the study. A.J.A. designed and executed the majority of the experimental procedures, analyzed the data, prepared the figures, and drafted the manuscript. J.L. assisted with the experimental work throughout, including cell culture and histology. H.R. established and maintained the C6/36 mosquito cell cultures and prepared the insect-cell-derived virus stocks. S.C. assisted with ALI-Skin maintenance and manuscript writing. L.-R.O. assisted with experimental troubleshooting, data interpretation, and manuscript drafting. J.K. assisted with troubleshooting experiments and contributed to manuscript writing. J.N. and T.F.E.B. established and validated the immunohistochemical staining protocols, performed the IHC on tissue sections, and analyzed and interpreted the stained skin sections. R.G. and J.M. provided resources and funding. All authors discussed the results, critically revised the manuscript, and approved the final version.

## Acknowledgements

R.G. acknowledges funding by the Carl-Zeiss-Stiftung (CZS UltraSens-Vir), the German Research Foundation (DFG 582953601) and the Medical Faculty of Ulm University (Bausteinprogramm L.S.B.N.0223). J.M. also acknowledges funding by CZS UltraSens-Vir. A.J.A., H.R. and S.C. are members of and acknowledge support by the International Graduate School in Molecular Medicine (IGradU) at Ulm University. L.-R.O. would like to acknowledge the project CANTAVAC 2.0 (Funding contract nb. 98856/20.12.2024, Sims code: 326920). The Leica TCS SP8 confocal microscope used for immunofluorescence imaging was funded by the Deutsche Forschungsgemeinschaft (DFG; project ID 432000323).

## Ethics Statement

All primary human cells used in this study were obtained from commercial suppliers as anonymized material. No human subjects, identifiable donor material or patient samples were involved, and no ethics approval was required.

## Conflict of Interest

The authors declare no conflict of interest.

## Data Availability Statement

RNA sequencing data generated in this study will be deposited in the NCBI Gene Expression Omnibus upon final publication. All other data that support the findings of this study are available from the corresponding author upon reasonable request.

## Notes

### Competing Interest Statement

The authors have declared no competing interest.

