## Supporting Information (Figures S1-S7 and Supplementary Tables 1-2) for "An Organotypic Human Skin Model for Arbovirus Infection"

** Corresponding author: Rüdiger Groß (ruediger.gross@uni-ulm.de).*


#### Supplementary Figures

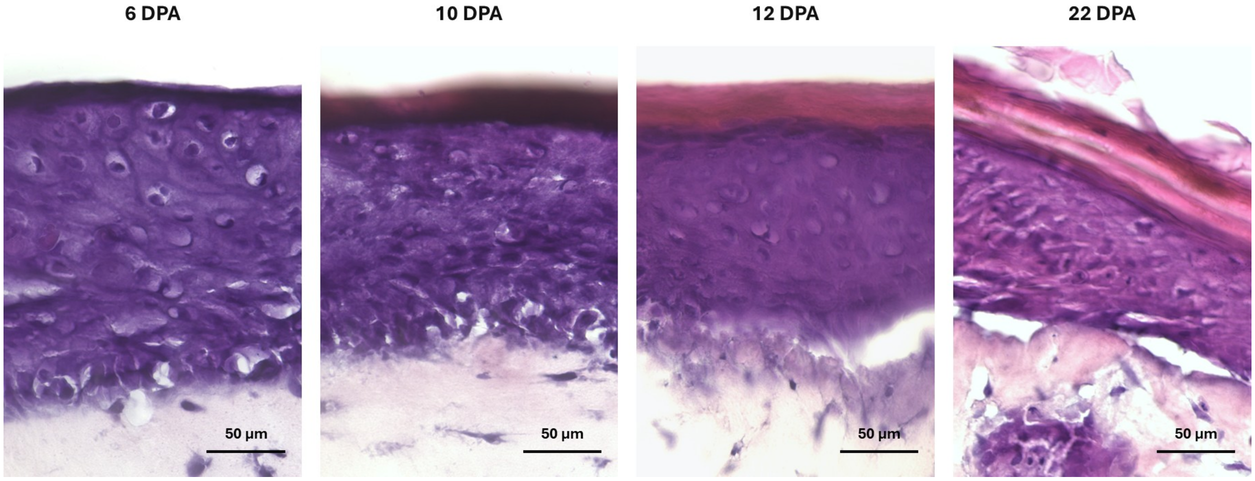


**Supplementary Figure S1. Maturation of the skin equivalent over time.** Hematoxylin and eosin (H&E) staining of mature ALI-Skins at 6, 10, 12 and 22 days post-airlift (dpa), showing progressive keratinocyte differentiation and establishment of the stratum corneum. Scale bars, 50 µm.

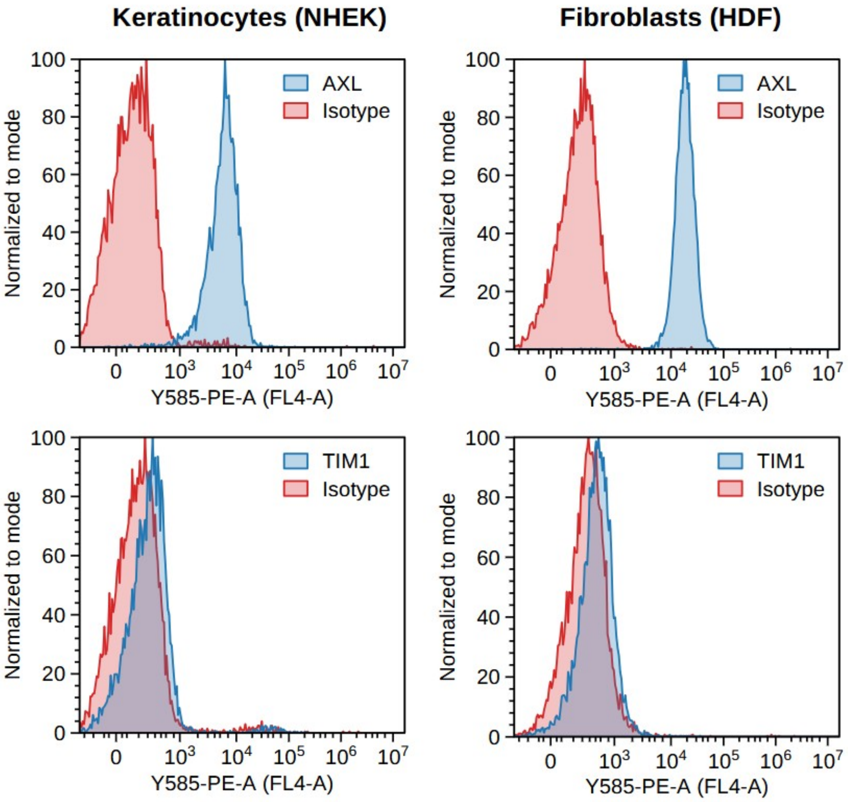


**Supplementary Figure S2. Phosphatidylserine-receptor expression on 2D primary skin cells.** AXL and TIM-1 surface expression on normal human epidermal keratinocytes (NHEK) and human dermal fibroblasts (HDF), each stained with a PE-conjugated anti-AXL or anti-TIM-1 antibody and compared with a PE isotype control. Histograms normalized to mode ($n = 1$).

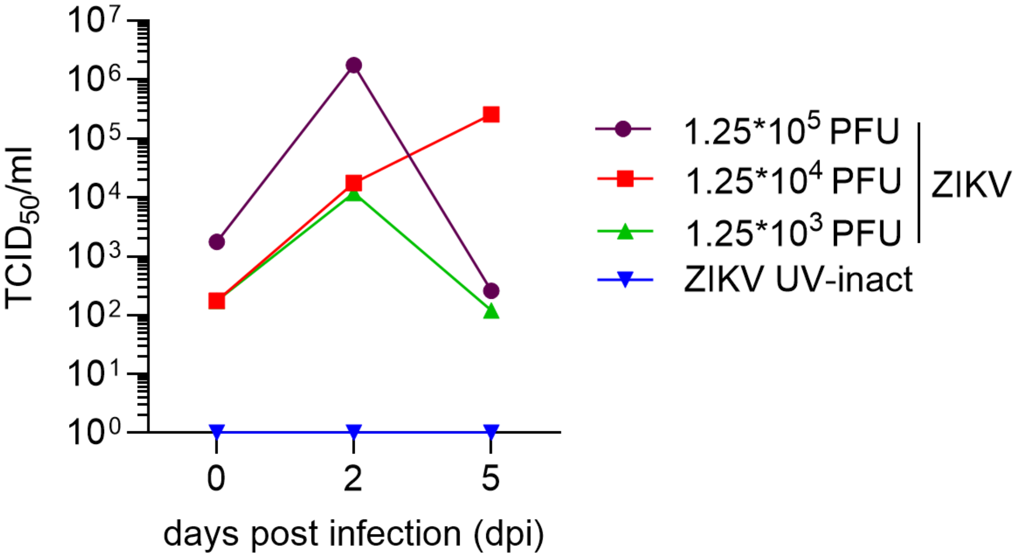


**Supplementary Figure S3**. **Titration of the ZIKV injection dose**. Tenfold serial dilutions of the ZIKV stock were injected into mature ALI-Skins and infectious titer in basal supernatant followed over time by endpoint titration (TCID50). Undiluted virus peaked at 2 dpi but was not maintained, and the 1:100 dilution ($1.25 \times 10^3$ PFU per ALI-Skin) rose transiently before declining by 5 dpi. The 1:10 dilution ($1.25 \times 10^4$ PFU per ALI-Skin) gave sustained productive infection and was adopted as the standard injection dose throughout. UV-inactivated ZIKV, injected undiluted at the highest dose tested ($1.25 \times 10^5$ PFU per ALI-Skin), served as the replication-negative control. Single pilot experiment, n = 1.

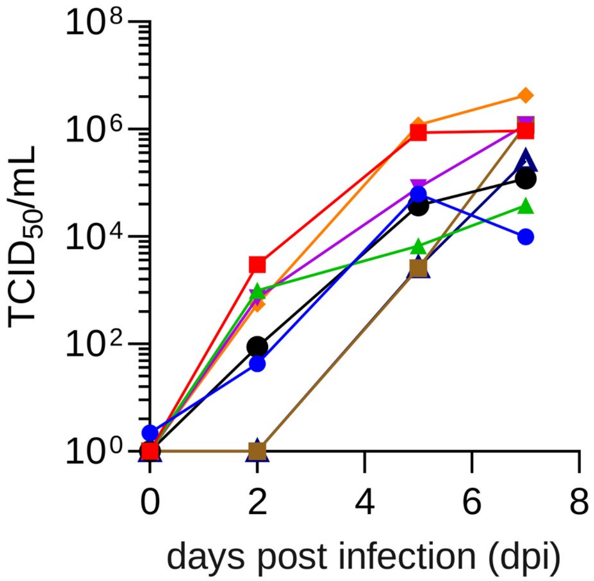


**Supplementary Figure S4. ZIKV replication kinetics across independent ALI-Skin batches.** Infectious titer in basal supernatant over time for each of eight independently assembled ALI-Skin batches. Each curve is one batch; points are the batch geometric mean of 1–6 ALI-Skins. Error bars are omitted because the number of ALI-Skins differs between batches. All eight batches supported productive replication with comparable kinetics; absolute titers at 7 dpi spanned approximately two $log_{10}$. ALI-Skin batch was therefore used as the unit of replication throughout, and all cross-arm comparisons were batch-matched. Samples with no detectable infectious virus are plotted at 1 $TCID_{50}$/mL.

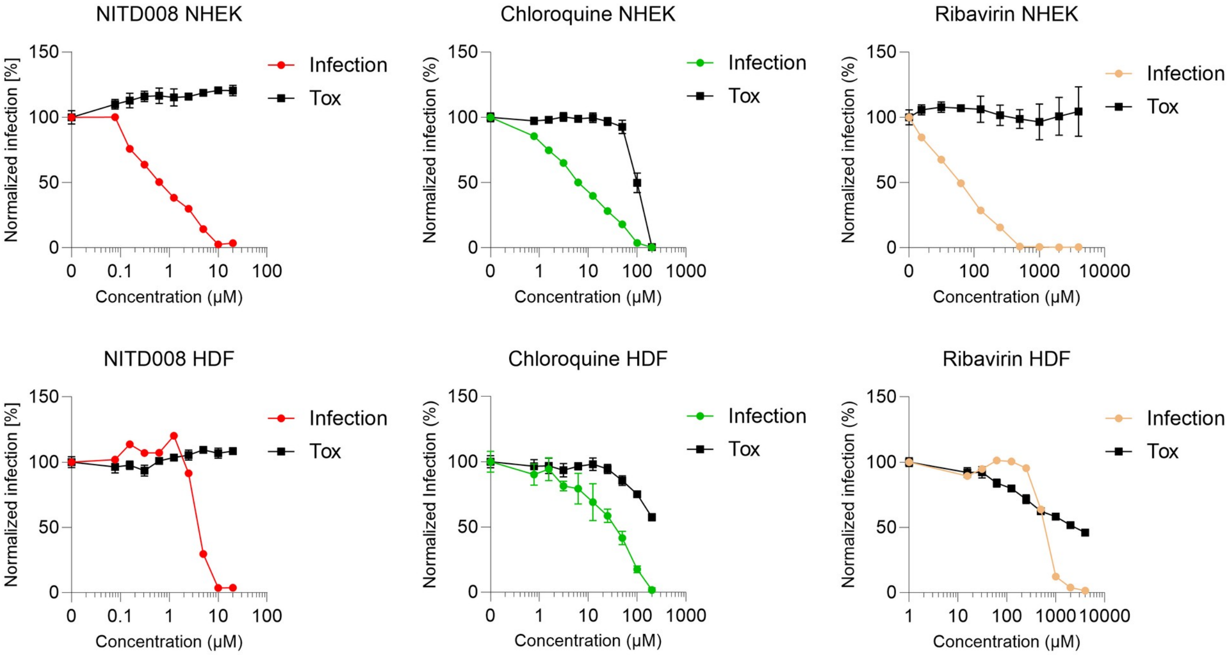


**Supplementary Figure S5. Antiviral activity in two-dimensional primary skin cell culture.** Dose–response of NITD008, chloroquine and ribavirin against ZIKV in primary human epidermal keratinocytes and dermal fibroblasts, with compound cytotoxicity measured in parallel on uninfected plates by CellTiter-Glo and plotted on the same axes. Infection was quantified at 2 dpi by 4G2 cell-based immunodetection (absorbance at 450 nm, corrected against uninfected cells), in triplicate wells per concentration from a single experiment; mean ± SD. NITD008 IC50 was 0.71 µM (95% CI 0.60–0.85) in keratinocytes and 4.19 µM (lower 95% confidence bound 3.59; upper bound not determined) in fibroblasts. Viability did not decline across the concentration range tested in either cell type, so CC50 exceeded the highest concentration applied (20 µM).

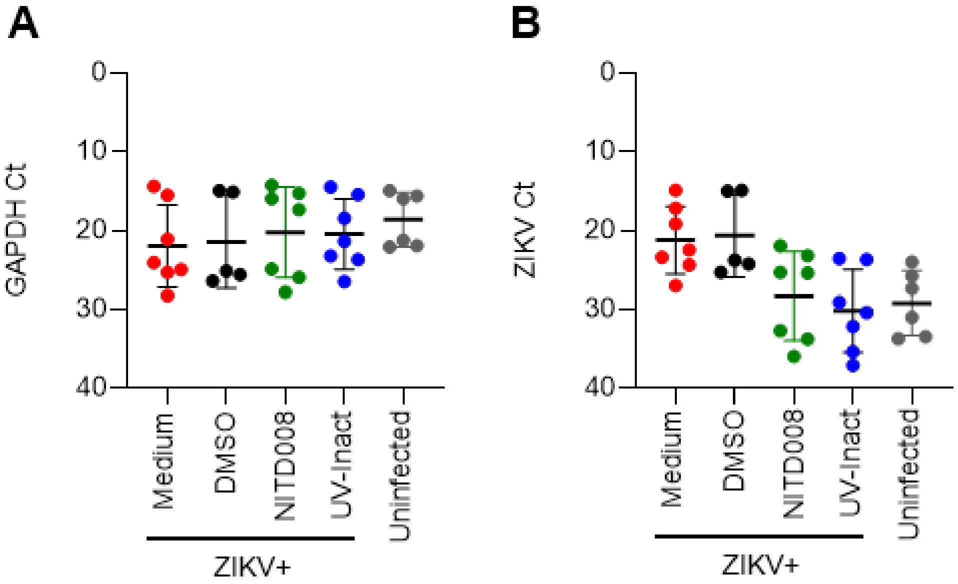


**Supplementary Figure S6. ZIKV and GAPDH RNA in ALI-Skin tissue.** Raw $C_T$ values underlying the ΔCt in Figure 5B. (A) GAPDH and (B) ZIKV $C_T$ at 7 dpi by duplex RT-qPCR for ZIKV only, ZIKV + DMSO vehicle, ZIKV + NITD008, UV-inactivated and uninfected ALI-Skins. Points, individual ALI-Skins; bars, arm means. Four independent ALI-Skin batches for ZIKV only, three for each other arm; single run, no technical replicates.

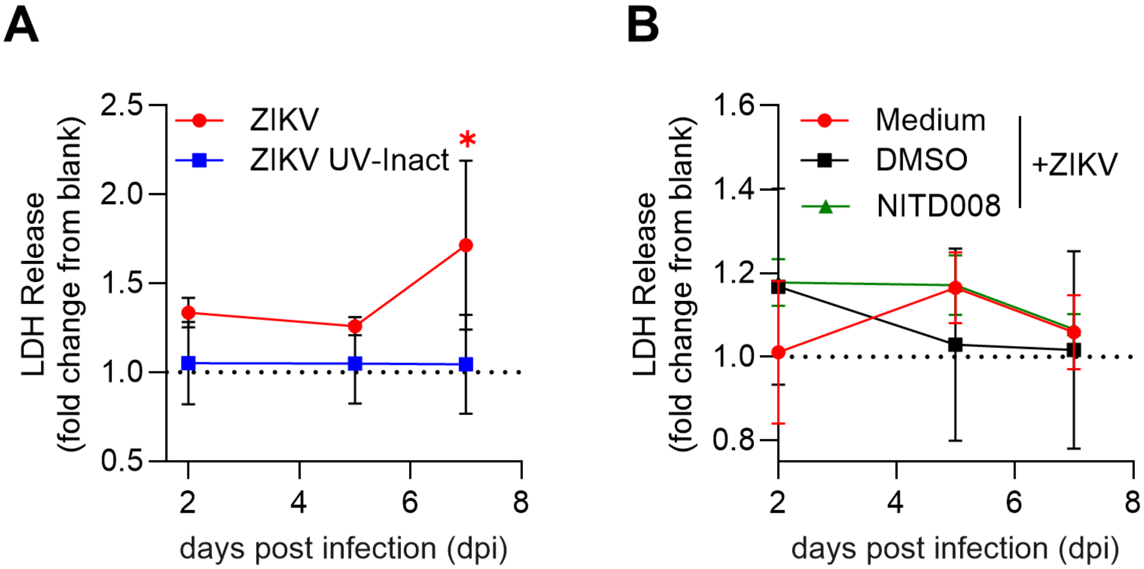


**Supplementary Figure S7. Lactate dehydrogenase (LDH) release across infection and treatment arms.** LDH release into basal medium, background-subtracted at 0 dpi and expressed as fold change over the blank arm of the same batch (dotted line at 1), at 2, 5 and 7 dpi; mean ± SEM. (A) ZIKV-injected and UV-inactivated ALI-Skins. $n = 3–4$ independent batches; ratio paired t-test of ZIKV versus UV-inactivated within batch, two-tailed: geometric mean ratio 1.39 (95% CI 0.50–3.86) at 2 dpi, 1.32 (0.59–2.93) at 5 dpi and 1.72 (1.02–2.89) at 7 dpi; *$p < 0.05$ at 7 dpi. (B) ZIKV + NITD008 and ZIKV + DMSO vehicle ALI-Skins. $n = 3$ independent batches; ratio paired t-test of ZIKV + NITD008 versus ZIKV + DMSO within batch, two-tailed: geometric mean ratio 1.05 (95% CI 0.39–2.83) at 2 dpi, 1.19 (0.50–2.85) at 5 dpi and 1.11 (0.40–3.08) at 7 dpi; no significant difference at any timepoint. Absence of an asterisk denotes no significant difference.

### Supplementary Tables

**Supplementary Table 1. Cytokine responses in the ALI-Skin model.**

Geometric mean fold changes between arms with 95% confidence intervals, from ratio paired t-tests on log10-transformed batch geometric means. The independent ALI-Skin batch is the unit of replication. No correction for multiple comparisons.

**Figure 4A**

| Analyte | Comparison | Fold change (95% CI) | p | Batches (n) | ALI-Skins |
| --- | --- | --- | --- | --- | --- |
| GM-CSF | ZIKV / UV | 1.42 (0.98–2.06) | 0.0551 | 3 | 13 vs 6 |
| IFN-α2 | ZIKV / UV | 1.46 (0.78–2.72) | 0.1197 | 3 | 13 vs 6 |
| IFN-λ1 | ZIKV / UV | 1.65 (0.93–2.92) | 0.0646 | 3 | 13 vs 6 |
| IL-10 | ZIKV / UV | 1.25 (0.62–2.54) | 0.3027 | 3 | 11 vs 6 |
| IL-12p70 | ZIKV / UV | 1.46 (1.22–1.74) | 0.0118 | 3 | 12 vs 6 |
| IL-1β | ZIKV / UV | 1.39 (0.61–3.18) | 0.2307 | 3 | 13 vs 6 |
| IL-6 | ZIKV / UV | 1.30 (0.72–2.36) | 0.1986 | 3 | 13 vs 6 |
| IL-8 | ZIKV / UV | 1.33 (0.83–2.16) | 0.1229 | 3 | 12 vs 6 |
| IP-10 | ZIKV / UV | 1.98 (0.46–8.56) | 0.1826 | 3 | 13 vs 6 |
| Panel-wide composite | ZIKV / UV | 1.46 (1.31–1.62) | 0.0040 | 3 | — |
| GM-CSF | Blank / UV | 0.90 (0.39–2.11) | 0.6562 | 3 | 6 vs 6 |

| Analyte | Comparison | Fold change (95% CI) | p | Batches (n) | ALI-Skins |
| --- | --- | --- | --- | --- | --- |
| IFN-α2 | Blank / UV | 0.82 (0.45–1.50) | 0.2978 | 3 | 5 vs 6 |
| IFN-λ1 | Blank / UV | 0.92 (0.44–1.92) | 0.6637 | 3 | 5 vs 6 |
| IL-10 | Blank / UV | 0.93 (0.49–1.78) | 0.6811 | 3 | 6 vs 6 |
| IL-12p70 | Blank / UV | 0.92 (0.50–1.70) | 0.6326 | 3 | 6 vs 6 |
| IL-1β | Blank / UV | 0.81 (0.28–2.30) | 0.4734 | 3 | 6 vs 6 |
| IL-6 | Blank / UV | 0.74 (0.57–0.96) | 0.0386 | 3 | 5 vs 6 |
| IL-8 | Blank / UV | 0.91 (0.35–2.34) | 0.6987 | 3 | 5 vs 6 |
| IP-10 | Blank / UV | 0.86 (0.33–2.30) | 0.5863 | 3 | 6 vs 6 |
| Panel-wide composite | Blank / UV | 0.87 (0.53–1.41) | 0.3324 | 3 | — |

**Figure 5C**

| Analyte | Comparison | Fold change (95% CI) | p | Batches (n) | ALI-Skins |
| --- | --- | --- | --- | --- | --- |
| GM-CSF | NITD008 / DMSO | 1.02 (0.96–1.07) | 0.3016 | 3 | 8 vs 7 |
| IFN-α2 | NITD008 / DMSO | 0.67 (0.38–1.18) | 0.0936 | 3 | 8 vs 7 |
| IFN-β | NITD008 / DMSO | 0.79 (0.68–0.92) | 0.0224 | 3 | 8 vs 7 |

| **Analyte** | **Comparison** | **Fold change (95% CI)** | **p** | **Batches (n)** | **ALI-Skins** |
| --- | --- | --- | --- | --- | --- |
| IFN-λ1 | NITD008 / DMSO | 0.61 (0.35–1.08) | 0.0658 | 3 | 8 vs 7 |
| IL-10 | NITD008 / DMSO | 0.91 (0.74–1.12) | 0.1914 | 3 | 7 vs 7 |
| IL-1β | NITD008 / DMSO | 0.82 (0.67–1.00) | 0.0505 | 3 | 8 vs 7 |
| IL-6 | NITD008 / DMSO | 0.70 (0.41–1.21) | 0.1064 | 3 | 8 vs 7 |
| IL-8 | NITD008 / DMSO | 0.84 (0.48–1.45) | 0.2961 | 3 | 8 vs 7 |
| IP-10 | NITD008 / DMSO | 0.28 (0.02–3.04) | 0.1472 | 3 | 8 vs 7 |
| Panel-wide composite | NITD008 / DMSO | 0.70 (0.47–1.04) | 0.0603 | 3 | — |
| GM-CSF | ZIKV / DMSO | 1.16 (0.88–1.53) | 0.1454 | 3 | 4 vs 7 |
| IFN-α2 | ZIKV / DMSO | 0.98 (0.88–1.10) | 0.5302 | 3 | 4 vs 7 |
| IFN-β | ZIKV / DMSO | 0.99 (0.75–1.33) | 0.9418 | 3 | 4 vs 7 |
| IFN-λ1 | ZIKV / DMSO | 1.01 (0.86–1.17) | 0.8955 | 3 | 4 vs 7 |
| IL-10 | ZIKV / DMSO | 1.00 (0.75–1.33) | 0.9588 | 3 | 4 vs 7 |
| IL-1β | ZIKV / DMSO | 0.89 (0.53–1.50) | 0.4485 | 3 | 4 vs 7 |
| IL-6 | ZIKV / DMSO | 1.10 (0.95–1.27) | 0.1137 | 3 | 4 vs 7 |

| **Analyte** | **Comparison** | **Fold change (95% CI)** | **p** | **Batches (n)** | **ALI-Skins** |
| --- | --- | --- | --- | --- | --- |
| IL-8 | ZIKV / DMSO | 1.14 (0.63–2.07) | 0.4509 | 3 | 4 vs 7 |
| IP-10 | ZIKV / DMSO | 0.77 (0.27–2.22) | 0.3976 | 3 | 4 vs 7 |
| Panel-wide composite | ZIKV / DMSO | 1.00 (0.74–1.34) | 0.9673 | 3 | — |

**Supplementary Table 2. Reactome pathways enriched in ZIKV-infected ALI-Skin.** All 118 Reactome terms reaching FDR $q < 0.05$ in preranked gene set enrichment of the 3 versus 3 comparison, ranked by normalized enrichment score. Leading edge / set size gives the number of genes driving the enrichment over the total tested in that set. Batch-blocked columns are the matched-batch sensitivity model (~ batch + condition, $n = 5$ ALI-Skins from the two batches represented in both arms). Asterisks mark the 16 representative pathways shown in Figure 3B. Reactome virus-response gene sets overlap extensively in their interferon-stimulated gene content, so several virus-specific terms are enriched as a consequence of the type I interferon response rather than independently.

| Reactome pathway | NES | FDR q | Leading edge / set size | Batch-blocked NES | Batch-blocked q |
| --- | --- | --- | --- | --- | --- |
| Interferon Alpha Beta Signaling * | +3.23 | < 0.001 | 36/62 | +3.25 | < 0.001 |
| Interferon Signaling | +2.97 | < 0.001 | 75/225 | +2.91 | < 0.001 |
| Interferon Gamma Signaling * | +2.90 | < 0.001 | 36/77 | +2.74 | < 0.001 |
| ISG15 Antiviral Mechanism * | +2.47 | < 0.001 | 11/72 | +2.35 | < 0.001 |
| SARS-CoV-2 Activates Modulates Innate and Adaptive Immune Responses | +2.33 | < 0.001 | 20/102 | +2.17 | 0.002 |
| Antiviral Mechanism by IFN-stimulated Genes * | +2.25 | < 0.001 | 28/138 | +2.27 | < 0.001 |
| DDX58 IFIH1-mediated Induction of Interferon-Alpha Beta * | +2.24 | < 0.001 | 21/67 | +2.08 | 0.005 |

| **Reactome pathway** | **NES** | **FDR q** | **Leading edge / set size** | **Batch-blocked NES** | **Batch-blocked q** |
| --- | --- | --- | --- | --- | --- |
| Negative Regulators of DDX58 IFIH1 Signaling | +2.19 | < 0.001 | 6/35 | +2.13 | 0.003 |
| Antigen Presentation Folding, Assembly and Peptide Loading of Class I MHC * | +2.19 | < 0.001 | 10/30 | +2.17 | 0.002 |
| ER-Phagosome Pathway | +2.08 | 0.003 | 27/74 | +1.72 | 0.14 |
| Packaging Of Telomere Ends | +2.05 | 0.007 | 11/18 | +1.00 | 0.82 |
| Antigen processing-Cross Presentation | +2.03 | 0.009 | 30/84 | +1.63 | 0.23 |
| Formation of the Cornified Envelope * | +2.00 | 0.01 | 39/96 | +2.00 | 0.01 |
| Keratinization * | +2.00 | 0.01 | 39/96 | +2.00 | 0.01 |
| TRAF6 Mediated IRF7 Activation | +1.97 | 0.02 | 7/16 | +2.27 | < 0.001 |
| Cleavage of the Damaged Purine | +1.96 | 0.01 | 12/21 | +1.07 | 0.76 |
| Recognition and Association of DNA Glycosylase With Site Containing an Affected Purine | +1.96 | 0.01 | 12/21 | +1.07 | 0.76 |

| **Reactome pathway** | **NES** | **FDR q** | **Leading edge / set size** | **Batch-blocked NES** | **Batch-blocked q** |
| --- | --- | --- | --- | --- | --- |
| Depurination | +1.96 | 0.01 | 12/21 | +1.07 | 0.76 |
| Interleukin-1 Family Signaling * | +1.94 | 0.02 | 60/128 | +1.38 | 0.44 |
| TRAF6 Mediated NF-kB Activation * | +1.93 | 0.02 | 14/24 | +1.86 | 0.05 |
| RNA Polymerase I Promoter Opening | +1.93 | 0.02 | 9/16 | +0.85 | 0.94 |
| RSV-host Interactions | +1.91 | 0.02 | 23/76 | +1.87 | 0.05 |
| DAP12 Interactions | +1.89 | 0.03 | 5/23 | +2.06 | 0.006 |
| Interleukin-1 Signaling | +1.88 | 0.03 | 50/100 | +1.25 | 0.58 |
| Respiratory Syncytial Virus Infection Pathway | +1.87 | 0.03 | 27/99 | +1.82 | 0.07 |
| Toll Like Receptor 3 (TLR3) Cascade * | +1.87 | 0.03 | 35/104 | +1.55 | 0.32 |
| SIRT1 Negatively Regulates rRNA Expression | +1.86 | 0.03 | 10/21 | +0.78 | 1.00 |
| DNA Methylation | +1.85 | 0.03 | 9/17 | +1.01 | 0.81 |
| Inhibition of DNA Recombination at Telomere | +1.85 | 0.03 | 16/33 | +1.21 | 0.62 |
| DNA Damage Telomere Stress Induced Senescence | +1.83 | 0.04 | 21/43 | +1.23 | 0.61 |

| Reactome pathway | NES | FDR q | Leading edge / set size | Batch-blocked NES | Batch-blocked q |
| --- | --- | --- | --- | --- | --- |
| Toll Like Receptor 7 8 (TLR7 8) Cascade | +1.83 | 0.04 | 35/100 | +1.59 | 0.28 |
| MyD88 Dependent Cascade Initiated on Endosome | +1.83 | 0.04 | 35/98 | +1.57 | 0.29 |
| MyD88-independent TLR4 Cascade | +1.83 | 0.04 | 35/107 | +1.50 | 0.36 |
| TRIF (TICAM1)-mediated TLR4 Signaling | +1.83 | 0.04 | 35/107 | +1.50 | 0.36 |
| TAK1-dependent IKK and NF-kappa-B Activation | +1.80 | 0.05 | 24/43 | +1.31 | 0.51 |
| Chromatin Modifications During the Maternal to Zygotic Transition (MZT) | +1.80 | 0.05 | 9/21 | +0.83 | 0.96 |
| Toll Like Receptor 4 (TLR4) Cascade | +1.79 | 0.05 | 41/132 | +1.57 | 0.29 |
| Signaling by BMP | -1.66 | 0.05 | 9/20 | -1.57 | 0.10 |
| Diseases of Metabolism | -1.67 | 0.05 | 49/193 | -1.51 | 0.14 |
| Translation | -1.67 | 0.04 | 113/292 | -2.43 | < 0.001 |
| Signaling by MET | -1.68 | 0.04 | 13/73 | -1.71 | 0.03 |
| Cardiogenesis | -1.69 | 0.04 | 8/16 | -1.22 | 0.46 |
| GPCR Ligand Binding | -1.70 | 0.04 | 35/146 | -1.84 | 0.01 |

| **Reactome pathway** | **NES** | **FDR q** | **Leading edge / set size** | **Batch-blocked NES** | **Batch-blocked q** |
| --- | --- | --- | --- | --- | --- |
| Collagen Formation | -1.71 | 0.04 | 20/69 | -1.72 | 0.03 |
| Regulation of CDH11 Expression and Function | -1.71 | 0.03 | 12/26 | -1.41 | 0.23 |
| Glycosaminoglycan Metabolism | -1.72 | 0.03 | 22/99 | -1.46 | 0.18 |
| Chaperone Mediated Autophagy | -1.72 | 0.03 | 13/17 | -2.09 | < 0.001 |
| Glycogen Metabolism | -1.73 | 0.03 | 13/22 | -1.77 | 0.02 |
| Kidney Development | -1.75 | 0.02 | 11/30 | -1.65 | 0.06 |
| A Tetrasaccharide Linker Sequence Is Required for GAG Synthesis | -1.76 | 0.02 | 5/19 | -1.73 | 0.03 |
| Platelet Degranulation | -1.76 | 0.02 | 30/96 | -1.94 | 0.004 |
| Crosslinking of Collagen Fibrils | -1.77 | 0.02 | 8/15 | -1.67 | 0.05 |
| Response to Elevated Platelet Cytosolic Ca2+ | -1.77 | 0.02 | 31/99 | -1.94 | 0.004 |
| Diseases of Glycosylation | -1.79 | 0.02 | 22/104 | -1.53 | 0.12 |
| Collagen Degradation | -1.79 | 0.02 | 19/44 | -1.76 | 0.02 |

| Reactome pathway | NES | FDR q | Leading edge / set size | Batch-blocked NES | Batch-blocked q |
| --- | --- | --- | --- | --- | --- |
| BBSome-mediated Cargo-Targeting to Cilium | -1.79 | 0.02 | 12/21 | -1.73 | 0.03 |
| Axon Guidance | -1.80 | 0.02 | 153/435 | -1.95 | 0.004 |
| RHO GTPases Activate PAKs | -1.82 | 0.01 | 5/19 | -1.61 | 0.07 |
| Nervous System Development | -1.83 | 0.01 | 159/453 | -1.96 | 0.003 |
| Glutamate Binding, Activation of AMPA Receptors and Synaptic Plasticity | -1.83 | 0.01 | 6/19 | -1.25 | 0.41 |
| Trafficking of AMPA Receptors | -1.83 | 0.01 | 6/19 | -1.25 | 0.41 |
| Defective B3GALT6 Causes EDSP2 and SEMDJL1 | -1.85 | 0.01 | 5/15 | -1.74 | 0.03 |
| Class A 1 (Rhodopsin-like Receptors) | -1.86 | 0.01 | 28/99 | -1.95 | 0.004 |
| Degradation of the Extracellular Matrix | -1.86 | 0.010 | 23/93 | -2.06 | $< 0.001$ |
| Defective B4GALT7 Causes EDS, Progeroid Type | -1.87 | 0.009 | 5/15 | -1.81 | 0.02 |
| Defective B3GAT3 Causes JDSSDHD | -1.88 | 0.008 | 5/15 | -1.76 | 0.02 |

| **Reactome pathway** | **NES** | **FDR q** | **Leading edge / set size** | **Batch-blocked NES** | **Batch-blocked q** |
| --- | --- | --- | --- | --- | --- |
| Muscle Contraction | -1.91 | 0.006 | 40/103 | -1.78 | 0.02 |
| Ca2+ Pathway | -1.93 | 0.004 | 26/47 | -1.84 | 0.01 |
| rRNA Processing | -1.93 | 0.004 | 88/222 | -2.43 | < 0.001 |
| Peptide Ligand-Binding Receptors | -1.93 | 0.004 | 21/61 | -2.00 | 0.002 |
| rRNA Processing in the Nucleus and Cytosol | -1.93 | 0.004 | 77/189 | -2.47 | < 0.001 |
| MET Activates PTK2 Signaling | -1.94 | 0.004 | 12/27 | -2.00 | 0.002 |
| Scavenging by Class A Receptors | -1.95 | 0.004 | 11/15 | -2.15 | < 0.001 |
| Cellular Response to Starvation | -1.99 | 0.002 | 77/146 | -2.63 | < 0.001 |
| Collagen Chain Trimerization | -2.00 | 0.002 | 10/28 | -1.97 | 0.003 |
| Integrin Cell Surface Interactions * | -2.01 | 0.002 | 20/60 | -2.17 | < 0.001 |
| Binding and Uptake of Ligands by Scavenger Receptors | -2.01 | 0.002 | 13/30 | -2.31 | < 0.001 |
| EGR2 and SOX10-mediated Initiation of Schwann Cell Myelination | -2.01 | 0.002 | 7/21 | -1.53 | 0.12 |
| Non-integrin membrane-ECM Interactions | -2.01 | 0.002 | 20/52 | -2.09 | < 0.001 |

| **Reactome pathway** | **NES** | **FDR q** | **Leading edge / set size** | **Batch-blocked NES** | **Batch-blocked q** |
| --- | --- | --- | --- | --- | --- |
| Major Pathway of rRNA Processing in the Nucleolus and Cytosol | -2.02 | 0.002 | 81/179 | -2.57 | < 0.001 |
| Influenza Infection | -2.02 | 0.002 | 79/152 | -2.39 | < 0.001 |
| MET Promotes Cell Motility | -2.03 | 0.002 | 14/38 | -1.99 | 0.002 |
| Collagen Biosynthesis and Modifying Enzymes * | -2.11 | < 0.001 | 25/48 | -2.03 | 0.001 |
| Diseases Associated With Glycosaminoglycan Metabolism | -2.13 | < 0.001 | 12/31 | -1.88 | 0.008 |
| Formation of the Ureteric Bud | -2.13 | < 0.001 | 7/15 | -1.88 | 0.007 |
| SARS-CoV-2 Modulates Host Translation Machinery | -2.15 | < 0.001 | 30/49 | -2.54 | < 0.001 |
| Post-translational Protein Phosphorylation | -2.18 | < 0.001 | 27/73 | -2.23 | < 0.001 |
| Regulation of IGF Transport and Uptake by Insulin-like Growth Factor Binding Proteins (IGFBPs) | -2.18 | < 0.001 | 28/83 | -2.22 | < 0.001 |

| Reactome pathway | NES | FDR q | Leading edge / set size | Batch-blocked NES | Batch-blocked q |
|---|---|---|---|---|---|
| Signaling by ROBO Receptors | -2.19 | < 0.001 | 80/189 | -2.61 | < 0.001 |
| Regulation of Expression of SLITs and ROBOs | -2.22 | < 0.001 | 82/149 | -2.77 | < 0.001 |
| Smooth Muscle Contraction | -2.24 | < 0.001 | 11/33 | -2.03 | 0.001 |
| Syndecan Interactions | -2.24 | < 0.001 | 12/26 | -2.09 | < 0.001 |
| mRNA Activation Upon Binding of the Cap-Binding Complex and eIFs, and Subsequent Binding to 43S | -2.31 | < 0.001 | 35/59 | -2.44 | < 0.001 |
| Elastic Fibre Formation * | -2.34 | < 0.001 | 18/40 | -2.09 | < 0.001 |
| Molecules Associated With Elastic Fibres | -2.36 | < 0.001 | 17/33 | -2.17 | < 0.001 |
| Ribosomal Scanning and Start Codon Recognition | -2.38 | < 0.001 | 35/58 | -2.53 | < 0.001 |
| Translation Initiation Complex Formation | -2.38 | < 0.001 | 35/58 | -2.51 | < 0.001 |
| Extracellular Matrix Organization * | -2.40 | < 0.001 | 71/216 | -2.42 | < 0.001 |

| **Reactome pathway** | **NES** | **FDR q** | **Leading edge / set size** | **Batch-blocked NES** | **Batch-blocked q** |
| --- | --- | --- | --- | --- | --- |
| Nonsense Mediated Decay (NMD) Enhanced by the Exon Junction Complex (EJC) | -2.43 | < 0.001 | 68/113 | -2.78 | < 0.001 |
| Nonsense-Mediated Decay (NMD) | -2.43 | < 0.001 | 68/113 | -2.78 | < 0.001 |
| Influenza Viral RNA Transcription and Replication | -2.46 | < 0.001 | 74/133 | -2.73 | < 0.001 |
| ECM Proteoglycans | -2.50 | < 0.001 | 20/50 | -2.56 | < 0.001 |
| SARS-CoV-1 Modulates Host Translation Machinery | -2.51 | < 0.001 | 29/36 | -2.71 | < 0.001 |
| Formation of the Ternary Complex, and Subsequently, the 43S Complex | -2.51 | < 0.001 | 35/51 | -2.64 | < 0.001 |
| Response of EIF2AK4 (GCN2) to Amino Acid Deficiency | -2.58 | < 0.001 | 67/99 | -3.06 | < 0.001 |
| SRP-dependent Cotranslational Protein Targeting to Membrane | -2.72 | < 0.001 | 75/110 | -3.15 | < 0.001 |

| **Reactome pathway** | **NES** | **FDR q** | **Leading edge / set size** | **Batch-blocked NES** | **Batch-blocked q** |
|---|---|---|---|---|---|
| Eukaryotic Translation Initiation | -2.74 | < 0.001 | 79/117 | -3.06 | < 0.001 |
| Cap-dependent Translation Initiation | -2.74 | < 0.001 | 79/117 | -3.06 | < 0.001 |
| Selenoamino Acid Metabolism | -2.77 | < 0.001 | 79/113 | -3.16 | < 0.001 |
| GTP Hydrolysis and Joining of the 60S Ribosomal Subunit | -2.80 | < 0.001 | 77/110 | -3.09 | < 0.001 |
| Nonsense Mediated Decay (NMD) Independent of the Exon Junction Complex (EJC) | -2.81 | < 0.001 | 71/93 | -3.10 | < 0.001 |
| Selenocysteine Synthesis | -2.82 | < 0.001 | 70/91 | -3.15 | < 0.001 |
| L13a-mediated Translational Silencing of Ceruloplasmin Expression | -2.82 | < 0.001 | 77/109 | -3.09 | < 0.001 |
| Viral mRNA Translation | -2.86 | < 0.001 | 69/87 | -3.19 | < 0.001 |
| Eukaryotic Translation Termination | -2.88 | < 0.001 | 70/91 | -3.16 | < 0.001 |
| Peptide Chain Elongation | -2.90 | < 0.001 | 70/87 | -3.21 | < 0.001 |

| Reactome pathway | NES | FDR q | Leading edge / set size | Batch-blocked NES | Batch-blocked q |
| --- | --- | --- | --- | --- | --- |
| Eukaryotic Translation Elongation * | -2.91 | < 0.001 | 74/92 | -3.26 | < 0.001 |
| Formation of a Pool of Free 40S Subunits | -2.93 | < 0.001 | 74/99 | -3.16 | < 0.001 |
